# ComProg resolves spatial cell-cell communication into dynamic communication programs and receiver responses

**DOI:** 10.64898/2026.11.25.769231

**Authors:** Xiwen Zhang, Manfei Bella Xie, Yichen Henry Liu, Tae Hyun Hwang, Haichun Yang, Xin Maizie Zhou

## Abstract

Spatial transcriptomics enables cell-resolved inference of ligand–receptor (LR) signaling, but the resulting communication maps are highly redundant, sensitive to LR database choice and difficult to relate to receiver-cell transcriptional responses while accounting for cell identity and spatial context. Here we present ComProg, a framework that organizes spatially inferred cell–cell communication into communication programs representing recurrent combinations of LR pairs and identifies associated transcriptional responses in receiver cells through cell-type- and niche-matched comparisons calibrated against synthetic negative-control genes. We applied ComProg to spatial transcriptomic datasets spanning mouse kidney injury and repair, non-small-cell lung cancer profiled in two and three dimensions, and gastric cancer during immune checkpoint blockade. ComProg identified compact sets of communication programs that tracked injury and repair, localized to distinct tumor compartments, recurred across serial sections and differed between treatment response states. In injured kidney, program-associated transcriptional responses were concentrated in receiver cell types expressing the corresponding receptors, supporting the biological specificity of the inferred associations. Together, ComProg provides a framework for reducing complex LR-level communication maps into interpretable and comparable signaling programs and linking these programs to transcriptional responses in specific receiver-cell populations.

## Introduction

Cell–cell communication (CCC) coordinates development, tissue homeostasis and immune responses, and its disruption contributes to diseases including cancer and organ injury ^1^. Early computational approaches inferred CCC from single-cell RNA sequencing by scoring the co-expression of ligands and their cognate receptors between annotated cell types ^2,3^. Spatial transcriptomics has since enabled CCC to be inferred within intact tissue, where the distance between sender and receiver cells constrains which signals can be exchanged ^4^. COMMOT, for example, uses collective optimal transport to estimate the signal that every cell sends and receives through each ligand–receptor (LR) pair while accounting for competition among ligands and receptors ^5^, and more than 100 tools now infer CCC from single-cell and spatial data ^6^. These methods have made it possible to map where intercellular signals are sent and received across a tissue.

This progression has shifted CCC inference from identifying potential interactions between cell types toward mapping signaling activity within tissues. However, two questions remain difficult to address: which communication processes operate in a tissue, and which receiver cells respond to them.

First, current methods typically report signaling for hundreds of individual LR pairs, many of which share ligands, receptors or receptor subunits ^3^. As a result, a single communication process is fragmented across many partially overlapping interactions, making the underlying processes difficult to identify. Moreover, the interactions inferred for individual pairs depend substantially on the LR database used ^4,7^, so conclusions drawn from any single pair may not be robust.

Second, locating a signal does not establish whether the receiver cell responds to it. Ligand binding can initiate intracellular signaling that alters the expression of downstream target genes, and the same ligand can induce distinct transcriptional responses in different cell types ^8^. Receiver responses therefore need to be assessed directly and within each cell type. Such assessment is challenging, because cells that receive more of a signal often also differ in cell type or occupy distinct spatial niches, and the spatial clustering of cell types and gene expression can inflate the apparent evidence for signaling. For example, spatial CCC tools, including COMMOT, have reported comparable numbers of communication events in randomized and original data ^9^, and spatial autocorrelation can further inflate statistical significance in spatial transcriptomic data ^10^.

An alternative approach is to organize inferred signals into a smaller set of communication programs and identify the receiver cells that respond to each program. We define a communication program as a recurring combination of ligand–receptor (LR) pairs that co-occur within cellular neighborhoods across a tissue. Such co-occurrence may reflect shared sender cells, common receiver cells, or a broader biological process, such as injury or inflammation. By capturing coordinated patterns across multiple LR interactions, communication programs provide a higher-level representation of candidate communication processes, allowing hundreds of inferred LR pairs to be summarized into a smaller set of interpretable programs. Mapping their spatial distributions and changes over time or treatment could reveal how communication processes are organized within tissues and how they evolve across biological conditions.

Realizing this approach requires addressing several challenges. First, overlapping LR interactions must be grouped into interpretable programs while preserving their links to individual ligands and receptors. Second, receiver responses must be distinguished from transcriptional differences associated with cell identity or spatial niche. Third, statistical significance must be assessed while accounting for the spatial structure of the data. Existing methods address aspects of these challenges. Tensor-cell2cell, LIANA+ and scCChain organize LR interactions into programs or modules ^11–13^, while FlowSig and SpiderNet further connect incoming signals to intracellular gene modules or downstream target genes ^14,15^. However, to our knowledge, none explicitly compares receiver cells of the same type and niche with and without exposure to a given program. Other methods focus more directly on receiver responses. NCEM and GITIII predict cellular gene expression from the surrounding neighborhood ^16,17^, whereas SPIDER and Renoir associate LR-pair or ligand activity with downstream target gene expression ^18,19^. These approaches provide insights into receiver responses, but operate at the level of neighboring cells or individual signaling interactions rather than communication programs. Integrating program-level CCC inference with receiver response analysis that accounts for cell identity and spatial context therefore remains an important methodological challenge.

Here, we present ComProg, a framework that organizes inferred CCC into communication programs and identifies their associated transcriptional responses in receiver cells. ComProg takes as input the output of a spatial CCC inference method, here COMMOT, which estimates the signaling received by each cell from its neighbors through individual LR pairs. It then analyzes these signals in two layers (Fig. 1). In the first layer, non-negative matrix factorization identifies communication programs defined by their core LR pairs and assigns each cell a usage score for each program. In the second layer, a receiver model predicts cellular gene expression from incoming communication programs and estimates the contribution of each program by removing it from the model input. Receiver cells exposed to a program are compared with unexposed cells of the same type and spatial niche, and responses are retained only when they exceed those observed for synthetic negative-control genes. Together, these analyses characterize the spatial and temporal usage of each program and identify receiver cell types exhibiting associated transcriptional responses.

**Fig. 1.**
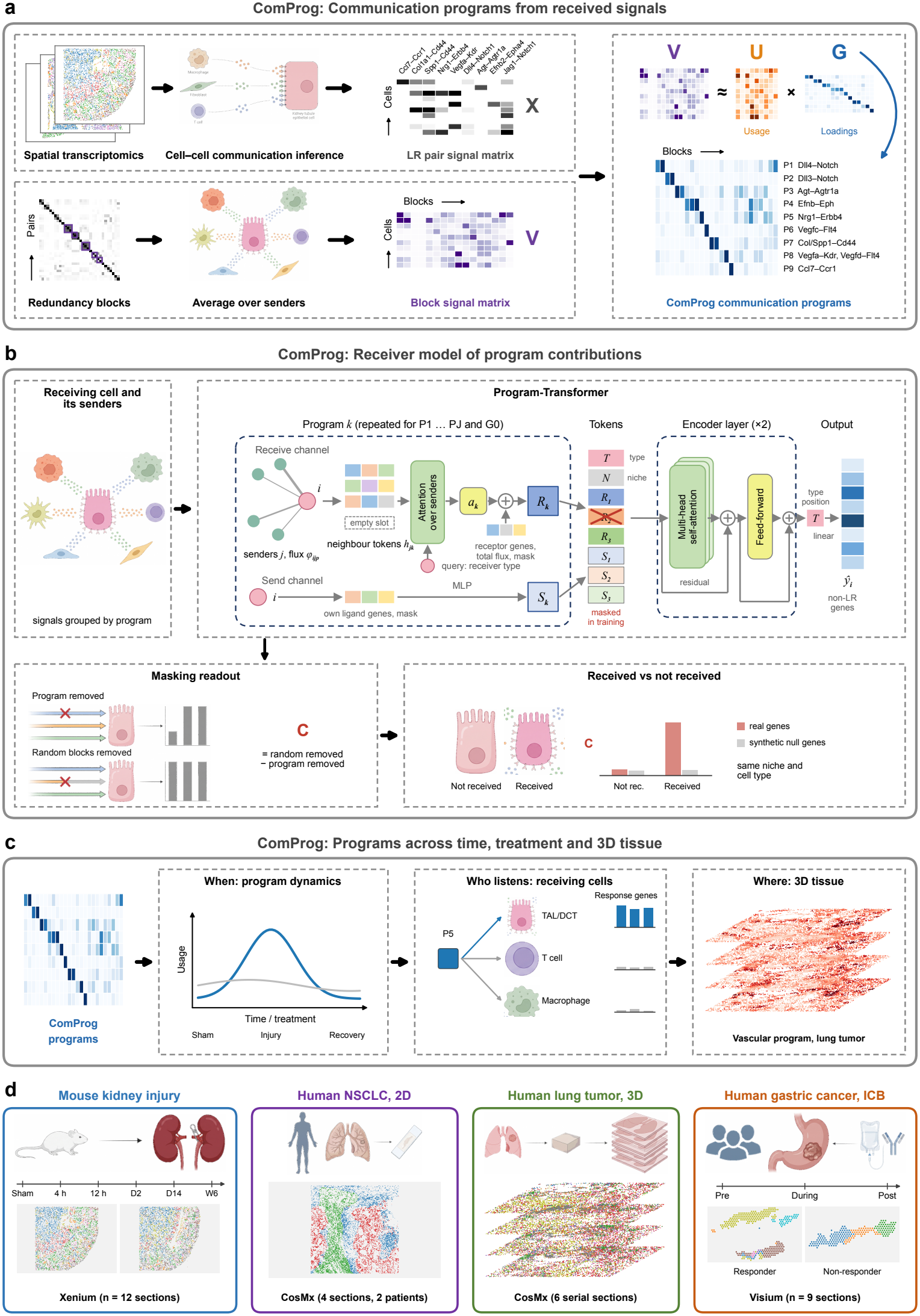
Overview of ComProg. **(a)** Layer 1, communication programs from received signals. A spatial CCC inference method (here COMMOT) estimates, from spatial transcriptomics, the signal each cell receives through each LR pair (LR pair signal matrix). LR pairs with highly correlated signals are merged into redundancy blocks, and block signals are averaged over the senders of each cell (block signal matrix *V*). Non-negative matrix factorization decomposes *V* into program usage *U* and loadings *G*, shown for the nine kidney programs (P1–P9) with their core LR pairs. **(b)** Layer 2, receiver model of program contributions. For each receiver cell, the programs sent by its neighbors, the shared background (G0), the cell type and the neighborhood composition are passed to a Transformer that predicts the expression of genes other than ligands and receptors. Each program enters as a receive token, which summarizes the signals received from senders through attention, and a send token, which summarizes the signals the cell sends. The contribution *C* of a program is the prediction after removing random blocks that carry a similar amount of signal minus that after removing the program (Eq. 14). Contributions are compared between cells of the same niche and cell type that do and do not receive the program, for real and synthetic negative-control genes. **(c)** Downstream analyses of program usage over time and treatment, of receiver cell types that respond to each program and of programs across serial sections. **(d)** Datasets, mouse kidney injury and repair (Xenium, 12 sections), human non-small-cell lung cancer (CosMx, 4 sections from 2 patients), a human lung tumor profiled in six serial sections (CosMx) and human gastric cancer before, during and after immune checkpoint blockade (Visium, 9 sections from 3 patients).

We applied ComProg to a mouse kidney injury time course, non-small-cell lung cancer (NSCLC) profiled in two and three dimensions, and gastric cancer sampled before, during and after immune checkpoint blockade. These datasets span different platforms, spatial resolutions and experimental designs. Across datasets, ComProg organized the LR interactions inferred by COMMOT into 9–14 communication programs, each traceable to its core LR pairs. The identified programs captured changes in communication during kidney injury and repair, localized to distinct tumor compartments, showed consistent patterns across serial tumor sections, and differed between the one treatment responder and two non-responders. In the kidney, program-associated transcriptional responses were concentrated in receiver cell types expressing the corresponding receptors, whereas responses inconsistent with receptor expression could not be distinguished from effects associated with the receiver cells’ injury states. Together, these results demonstrate the utility of ComProg for summarizing LR-level CCC inference into interpretable communication programs and relating these programs to receiver-cell transcriptional responses across diverse tissue contexts.

## Results

### ComProg identifies interpretable communication programs and maps receiver responses

Spatial CCC methods infer signaling activity through hundreds of individual ligand–receptor (LR) pairs, but provide limited insight into the underlying communication processes or their effects on receiver cells. To address these limitations, we developed ComProg, a framework that organizes inferred LR signals into communication programs and identifies their associated transcriptional responses in receiver cells (Fig. 1). We applied ComProg to four datasets spanning different platforms, spatial resolutions and experimental designs (Fig. 1d). Communication programs were identified and numbered independently for each dataset.

ComProg takes cell-level LR signaling estimates from an existing spatial CCC method as input. Here, we used COMMOT ^5^, which integrates ligand and receptor expression with intercellular distances to estimate signaling between neighboring cells for each LR pair in CellChatDB ^3^ (Fig. 1a). These estimates form a cell-by-LR-pair matrix, typically comprising hundreds of LR pairs.

The first layer of ComProg organizes these LR-level signals into a smaller set of communication programs (Fig. 1a). LR pairs with highly similar signaling profiles across cells, often due to shared ligands or receptor subunits, are first grouped into blocks. Blocks that are not specific to individual programs are assigned to a shared background component, G0, allowing the remaining programs to capture more distinctive signaling patterns. Non-negative matrix factorization (NMF) then identifies recurring combinations of blocks that collectively explain the observed signaling profiles across cells. Each combination defines a communication program, and the signaling profile of each cell is represented as a weighted combination of these programs. The factorization produces a program usage score for each cell and a block loading for each program, indicating the contribution of individual blocks to that program. To improve the stability and interpretability of program assignments, LR pairs consistently assigned to the same program across 30 independent factorizations are designated as its core LR pairs. This allows each program to be traced back to specific ligands and receptors, while cell-level usage scores enable its spatial distribution to be mapped and compared across tissue sections, time points and patients. The resulting programs also provide the units for downstream receiver response analysis.

The second layer of ComProg evaluates transcriptional responses associated with individual communication programs (Fig. 1b). We applied this analysis to the kidney dataset (Methods). A Transformer-based receiver model predicts the expression of non-LR genes in each cell from its incoming communication programs, cell type and neighborhood cell-type composition. Before training, gene expression is centered relative to cells from the same tissue section, cell type and niche. This normalization focuses the model on transcriptional variation among comparable cells, reducing the influence of differences in cell identity and spatial context. To quantify the contribution of each program, ComProg removes its constituent blocks from the receiver model input and measures the resulting change in predicted gene expression relative to the removal of random blocks carrying comparable amounts of signal (Methods). A positive contribution indicates that the program supports higher predicted expression of a target gene than an equivalent amount of randomly selected signaling input.

Finally, ComProg assesses whether cells receiving a program exhibit transcriptional responses that distinguish them from comparable non-receiving cells. Using held-out cells, it compares program contributions between receiving and non-receiving cells within the same receiver cell type and spatial niche. Because spatially neighboring cells may exhibit correlated gene expression independently of signaling, conventional statistical tests can overestimate significance. To account for this spatial dependence, ComProg introduces synthetic negative-control genes that reproduce the spatial patterns of the observed data without being associated with signaling. A response is reported only when the contribution of a real gene exceeds the negative-control threshold. Together, these analyses identify receiver cell types and genes exhibiting significant program-associated responses (Fig. 1b,c and Methods).

### An injury-induced chemokine program shifts across spatial niches during kidney repair

Acute kidney injury triggers a coordinated cellular response in which injured tubular cells recruit myeloid cells, while a subset of nephrons undergoes failed repair and sustains inflammation for weeks ^20,21^. For example, failed-repair proximal tubule (PT) cells express *Ccl2, Ccl7* and *Csf1* and remain surrounded by macrophages at later stages of injury ^20^. However, how injury-induced intercellular signals are spatially organized and change during kidney repair remains unclear.

To investigate these dynamics, we applied ComProg to a published Xenium dataset of mouse kidneys following bilateral ischemia–reperfusion injury ^22^. The dataset spans six time points, from sham-operated controls to 6 weeks after injury, with both kidneys from one mouse profiled at each time point, yielding 12 sections and 318,987 cells (Fig. 2a). Changes in cellular composition followed the expected progression of injury and repair. Injured PT cells accounted for 33% of all cells at 12 h, while fibroblast and immune cell populations expanded by day 14 (Fig. 2b), consistent with the original study ^22^. This dataset therefore provided an opportunity to examine how spatial communication patterns evolve during kidney injury and repair.

**Fig. 2.**
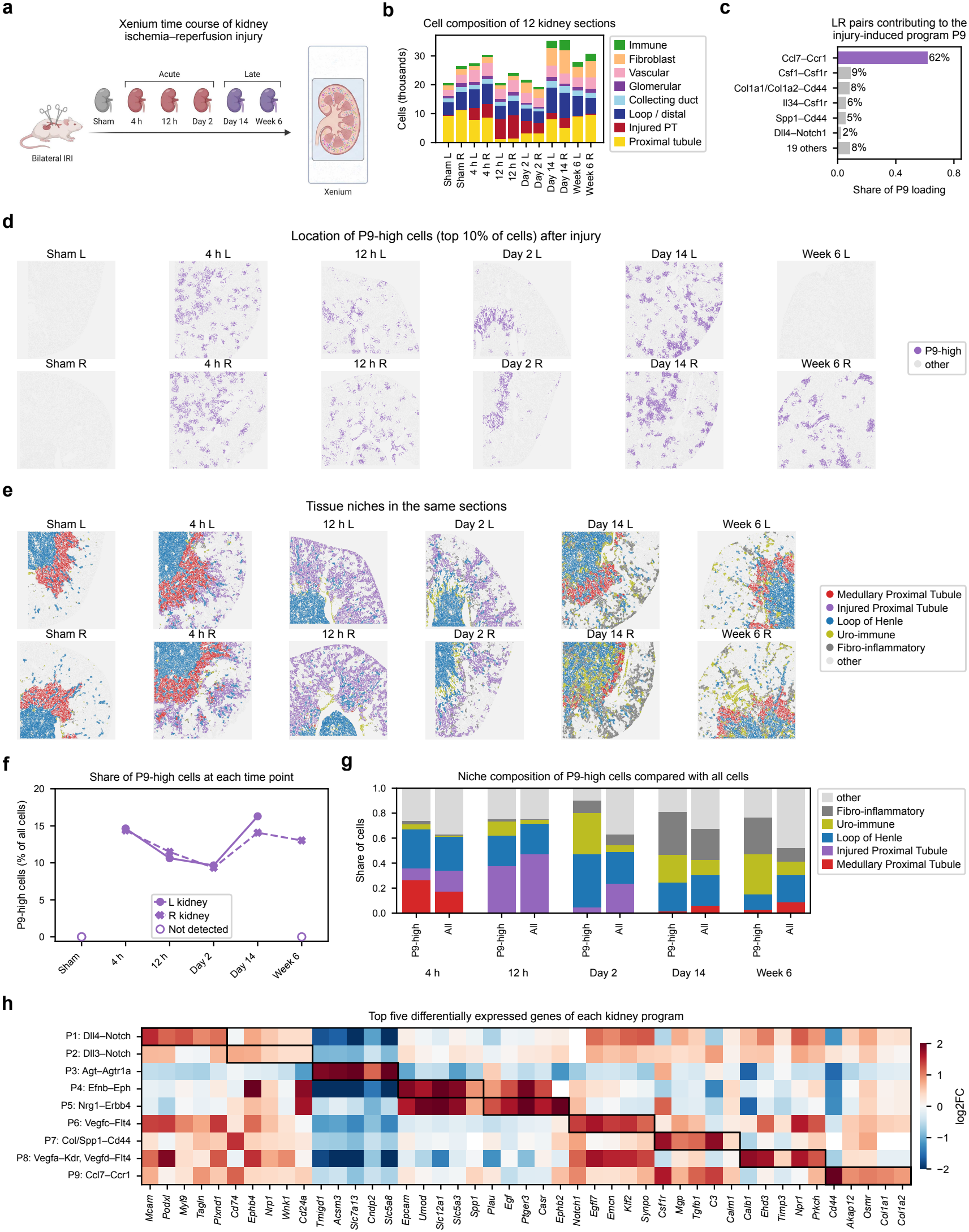
ComProg identifies an injury-induced communication program in the kidney. **(a)** Study design. One male mouse was profiled by Xenium at each of six time points after bilateral ischemia–reperfusion injury (IRI), with the left (L) and right (R) kidney profiled at each time point (12 sections, 318,987 cells). **(b)** Number of cells in each section, by cell lineage. PT, proximal tubule. **(c)** Share of the loading of P9 contributed by each LR pair. Purple, core pair. Pairs contributing less than 2% are grouped. **(d)** P9-high cells (purple), the 10% of cells with the highest P9 usage under a single threshold for all 12 sections, with other cells in grey. **(e)** Five of the nine niches annotated in the original study, for the sections in **d**, with other niches in light grey. **(f)** Percentage of P9-high cells in each section over time. Solid and dashed lines, left and right kidneys. Open circles, sections in which Ccl7–Ccr1 was below the detection threshold of COMMOT. **(g)** Share of P9-high cells and of all cells in each niche at each time point, with both kidneys pooled. At week 6, P9-high cells come from the right kidney only. **(h)** Top five differentially expressed genes of each program between program-high cells and all other cells (two-sided Wilcoxon rank-sum test, Benjamini–Hochberg-adjusted *P <* 0.05), after removing the genes of the program’s own LR pairs. Genes shown for an earlier program are not repeated. Boxes mark the genes of each program. Color, log_2_ fold change, clipped at ±2.

COMMOT identified 32 LR pairs across these sections. The first layer of ComProg assigned 11 pairs without program-specific signals to the shared background component and organized the remaining pairs into nine communication programs (Extended Data Fig. 1a). To examine their temporal dynamics, we defined program-high cells using the top 10% of program usage scores under a common threshold across all sections and tracked their abundance over time (Fig. 2f). Among the nine programs, only P9 showed a distinct injury-induced pattern. P9 was dominated by Ccl7–Ccr1, which contributed 62% of the program loading, with smaller contributions from Csf1–Csf1r (9%), collagen–Cd44 (8%), Il34–Csf1r (6%) and Spp1–Cd44 (5%) (Fig. 2c). Ccl7 promotes monocyte and neutrophil recruitment to the injured kidney ^23^, while its receptor Ccr1 contributes to inflammatory cell infiltration following renal ischemia–reperfusion injury ^24^. The program also included Csf1 and Il34, two ligands of Csf1r with distinct roles in kidney injury and repair. CSF-1 promotes tubular epithelial repair ^25^, whereas tubular IL-34 contributes to macrophage-mediated tubular injury ^26^. Thus, P9 brings together signaling interactions associated with myeloid recruitment, inflammation and tubular repair. Ccl7–Ccr1 was undetectable in both sham kidneys, whereas P9-high cells accounted for 9–16% of cells in each section from 4 h to day 14 and 13% of cells in the right kidney at 6 weeks (Fig. 2f). This temporal pattern is consistent with the reported induction and prolonged persistence of renal Ccl7 following acute kidney injury ^27^. Because block-level signals are normalized within each section before factorization, program usage reflects the relative distribution of signaling patterns rather than their absolute strength. Accordingly, these results indicate the presence and spatial distribution of P9 across time points, without establishing changes in its absolute signaling intensity.

We next examined how the spatial distribution of P9 changed during injury and repair by comparing P9-high cells with the tissue niches annotated in the original study (Fig. 2d,e). P9-high cells showed a pronounced shift in niche enrichment over time (Fig. 2g). At 4 h, they were enriched in the medullary PT niche, which contains the S3 segments particularly susceptible to ischemic injury ^28^. By day 2, P9-high cells were concentrated in the uro-immune niche, which accounted for 33% of P9-high cells but only 5% of all cells. At day 14 and 6 weeks, they were predominantly associated with the fibro-inflammatory niche, characterized by enrichment of failed-repair PT cells, fibroblasts and immune cells ^22^. Notably, P9-high cells were not enriched in the injured PT niche at 12 h, despite the peak abundance of injured PT cells at this time point.

Finally, we examined whether individual communication programs were associated with distinct cellular populations and transcriptional profiles. For each program, we compared gene expression between program-high cells and all other cells, excluding genes encoding the program’s constituent ligands and receptors to avoid directly recovering features used to define the programs (Fig. 2h and Methods). The most highly enriched genes revealed recognizable cell-type signatures across programs. For example, cells with high usage of the Nrg1–Erbb4 program (P5) showed elevated expression of *Slc12a1*, a defining transporter of the thick ascending limb (TAL) ^29,30^, along with *Umod*, which encodes the major TAL glycoprotein uromodulin ^31^, and *Casr*, which encodes the TAL calcium-sensing receptor ^32^. Similarly, PT transporter genes, including *Slc5a8* and *Slc7a13*, characterized the angiotensinogen program (P3), endothelial markers such as *Emcn* and *Ehd3* characterized the VEGF programs (P6 and P8), and myeloid and stromal markers characterized the collagen/Spp1–Cd44 program (P7) (Fig. 2h). The ligand and receptor associated with P3 also showed coordinated changes during PT injury. Within the cortical PT niche, *Agt* and *Agtr1a* expression declined at 12 h, coinciding with the peak abundance of injured PT cells, to approximately one half and one quarter of their respective sham levels, before recovering by day 2 (Extended Data Fig. 1b). Together, these findings show that ComProg organizes LR-level signaling into programs associated with distinct cellular populations and captures their changing spatial distributions throughout kidney injury and repair.

### ComProg links kidney communication programs to cell-type-specific transcriptional responses

The spatial distribution of a communication program does not necessarily indicate which cells respond to it. We therefore applied the second layer of ComProg to identify receiver cell types exhibiting transcriptional responses associated with each program. We hypothesized that the strongest responses would occur in cell types expressing the corresponding receptors. For each program and receiver cell type, ComProg compared held-out cells within the same spatial niche, assessing whether gene-level contributions varied with the amount of program signal received beyond the variation observed for synthetic negative-control genes (Fig. 3a). Because many cells received no signal from a given program, these comparisons primarily distinguished receiving from non-receiving cells (Methods). Consistent with our hypothesis, response genes were concentrated in a limited number of receiver cell types expressing the corresponding receptors. The Nrg1–Erbb4 program was associated with 15 and 16 response genes in thick ascending limb (TAL) and distal convoluted tubule (DCT) cells, respectively, the two cell types with the highest *Erbb4* expression in these sections (detected in 55% and 20% of cells, respectively). The VEGF-A/D program (P8) had 20 response genes in glomerular endothelial cells, which express the VEGF receptor Kdr ^29,33^. Similarly, the collagen/Spp1–Cd44 program had 22 response genes in injured proximal tubule (PT) cells and 14 in immune cells, consistent with the involvement of Spp1–Cd44 signaling in kidney injury ^34,35^. In contrast, most other program–receiver cell type combinations showed few or no response genes. Thus, the inferred responses were concentrated in specific combinations of communication programs and receiver cell types rather than broadly distributed across the tissue.

**Fig. 3.**
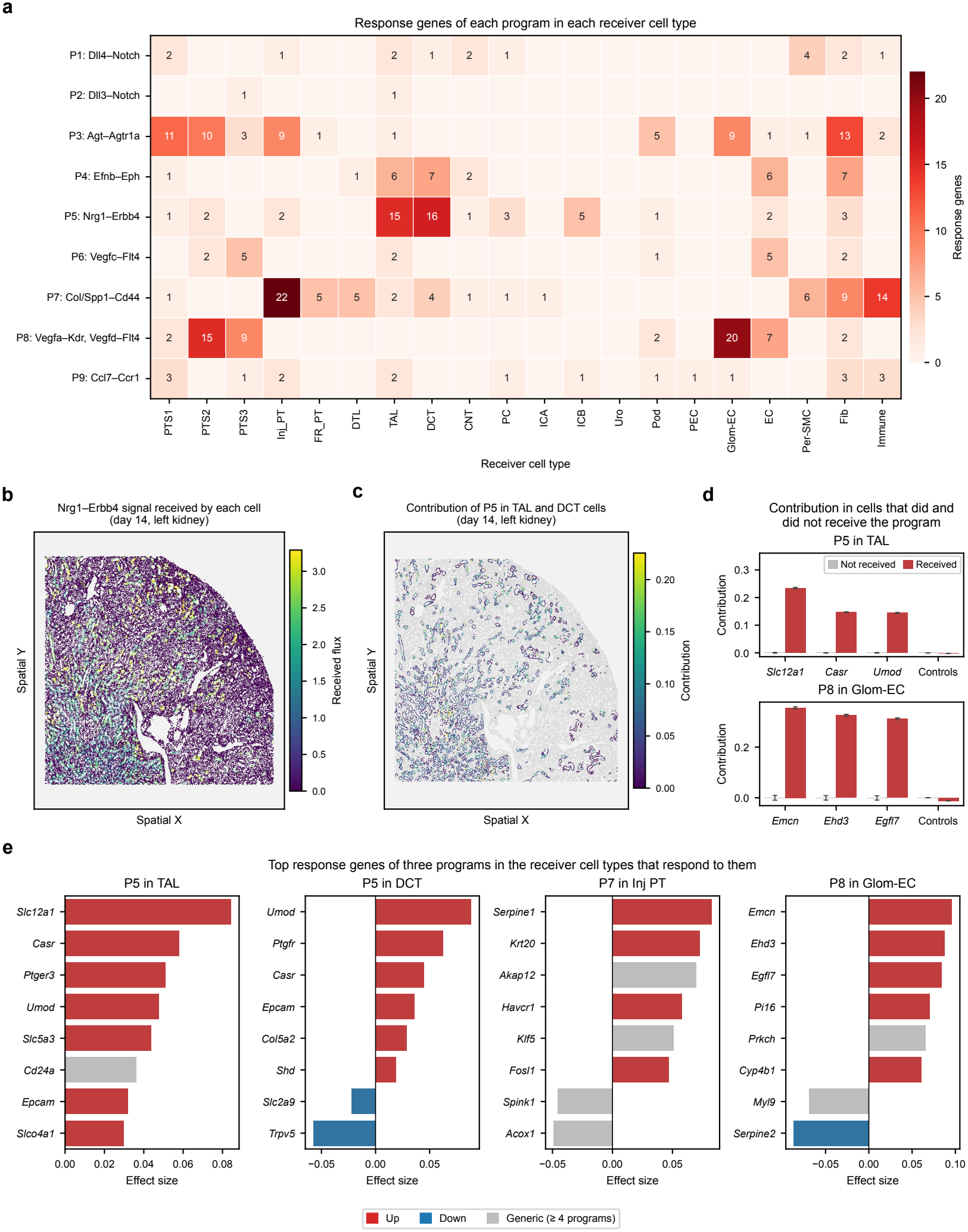
ComProg identifies the receiver cells that respond to kidney communication programs. **(a)** Number of response genes for each program (rows) and receiver cell type (columns), excluding generic genes that respond to four or more programs. Response genes were identified in held-out cells by comparing cells of the same niche that do and do not receive the program, calibrated against synthetic negative-control genes (Methods). PTS1–3, proximal tubule S1–S3 segments; Inj_PT, injured PT; FR_PT, failed-repair PT; DTL, descending thin limb; TAL, thick ascending limb; DCT, distal convoluted tubule; CNT, connecting tubule; PC, principal cells; ICA/ICB, intercalated cells type A/B; Uro, urothelium; Pod, podocytes; PEC, parietal epithelial cells; Glom-EC, glomerular endothelial cells; EC, other endothelial cells; Per-SMC, pericytes and smooth muscle cells; Fib, fibroblasts. **(b)** Nrg1–Erbb4 flux received by each cell, as inferred by COMMOT, in the day 14 left kidney. **(c)** Mean contribution of the Nrg1–Erbb4 program (P5) to its upregulated response genes in TAL and DCT cells of the same section, relative to cells of the same type and niche that do not receive P5, with other cells in grey. **(d)** Contribution of P5 to *Slc12a1, Casr* and *Umod* in TAL cells (top) and of the VEGF program (P8) to *Emcn, Ehd3* and *Egfl7* in glomerular endothelial cells (bottom), in cells that do and do not receive the program, relative to the mean of cells that do not. Controls, synthetic negative-control genes. Bars, means. Error bars, 95% bootstrap confidence intervals. **(e)** Top response genes for P5 in TAL and DCT cells, the collagen/Spp1–Cd44 program (P7) in injured PT cells and P8 in glomerular endothelial cells, ranked by effect size (Methods). Red, increased. Blue, decreased. Grey, generic genes.

We next examined the Nrg1–Erbb4 program in a day 14 kidney section to investigate how broadly distributed signals could be associated with transcriptional responses in only a subset of receiver cell types (Fig. 3b,c). Although COMMOT inferred incoming Nrg1–Erbb4 signaling across multiple cell types, ComProg found that its contributions to response gene expression were confined to TAL and DCT cells. Within the loop of Henle niche, TAL cells receiving Nrg1–Erbb4 signaling showed higher expression of *Slc12a1, Casr* and *Umod* than non-receiving TAL cells, whereas synthetic negative-control genes showed no corresponding differences (Fig. 3d). To assess whether these associations were also supported by observed gene expression, we directly compared the measured expression levels (Methods). *Slc12a1* expression was 0.59 standard deviations higher in receiving TAL cells, and the difference remained at 0.53 standard deviations when the comparison was restricted to cells within the same 100-*μ*m square. Thus, the association persisted even among spatially proximate cells of the same type.

A similar pattern was observed for the VEGF-A/D program in glomerular endothelial cells. Cells receiving this program expressed higher levels of *Emcn, Ehd3* and *Egfl7* than non-receiving glomerular endothelial cells (Fig. 3d,e). *Emcn* encodes endomucin, a component of the endothelial surface ^36^, *Egfl7* encodes a secreted endothelial factor involved in vascular tube formation ^37^, and *Ehd3* is specifically expressed in glomerular endothelium ^38^. These responses are consistent with the established role of podocyte-derived VEGF-A in maintaining the glomerular endothelium ^39^.

Not all inferred responses were consistent with receptor expression, however, highlighting the importance of interpreting these associations in the context of cellular state. The VEGF-A/D program also had 15 and 9 response genes in S2 and S3 PT cells, respectively, despite low Kdr expression in these populations. These responses were dominated by reduced expression of PT differentiation genes, a characteristic signature of injured PT cells ^20^, suggesting that they may reflect injury-associated transcriptional changes rather than direct VEGF signaling. Similarly, response genes associated with the collagen/Spp1–Cd44 program in injured PT cells included *Havcr1*, encoding the injury marker KIM-1^40^, and *Krt20*, which is induced in proximal tubules during progressive injury ^41^. Because Cd44 expression is itself induced in injured tubules ^42^, the inferred exposure to this program may be closely associated with injury state. Cells expressing more receptor are inferred to receive more signal, making it difficult to distinguish signaling-associated responses from transcriptional changes driven by injury. Thus, ComProg identified the receiver cell types that respond to each program and their associated response genes. The strongest responses occurred in cell types expressing the corresponding receptors, whereas responses inconsistent with receptor expression could not be distinguished from the injury state of the receiver cells.

### Endothelial programs distinguish venular and lymphocyte-rich regions of lung tumors and recur in a second tumor

Leukocytes exit the circulation primarily through post-capillary venules, whose endothelium expresses the atypical chemokine receptor ACKR1^43^. In the human lung, ACKR1 serves as a marker of venular endothelial cells ^44^. Rather than mediating conventional receptor signaling, ACKR1 transports chemokines across the endothelium ^45^. However, the spatial distribution of venular chemokine signaling within lung tumors, and its relationship with the adhesion signals involved in lymphocyte retention, remain unclear.

To investigate these relationships, we applied ComProg to a CosMx section of non-small-cell lung cancer (NSCLC) ^46^, annotated in the public dataset for tumor, stroma and abnormal epithelium, and to six serial sections from a second lung tumor ^47^ (Fig. 4a,b). For the two-dimensional section, we specified 20 programs to resolve endothelial signaling patterns (Methods). ComProg identified 14 programs with core ligand–receptor (LR) pairs, including four endothelial programs (Fig. 4b). These included a junctional program (P5) comprising CDH5, PECAM1, ESAM and VEGFC–KDR, a PDGF program (P2) comprising PDGFB–PDGFRA, and two chemokine–ACKR1 programs: P3, containing CXCL5/8 and CCL18–ACKR1, and P12, containing CCL5–ACKR1. Although P3 and P12 share the same receptor, their distinct ligand compositions allow them to be resolved as separate programs, a distinction that would be obscured by receptor-centered analysis.

**Fig. 4.**
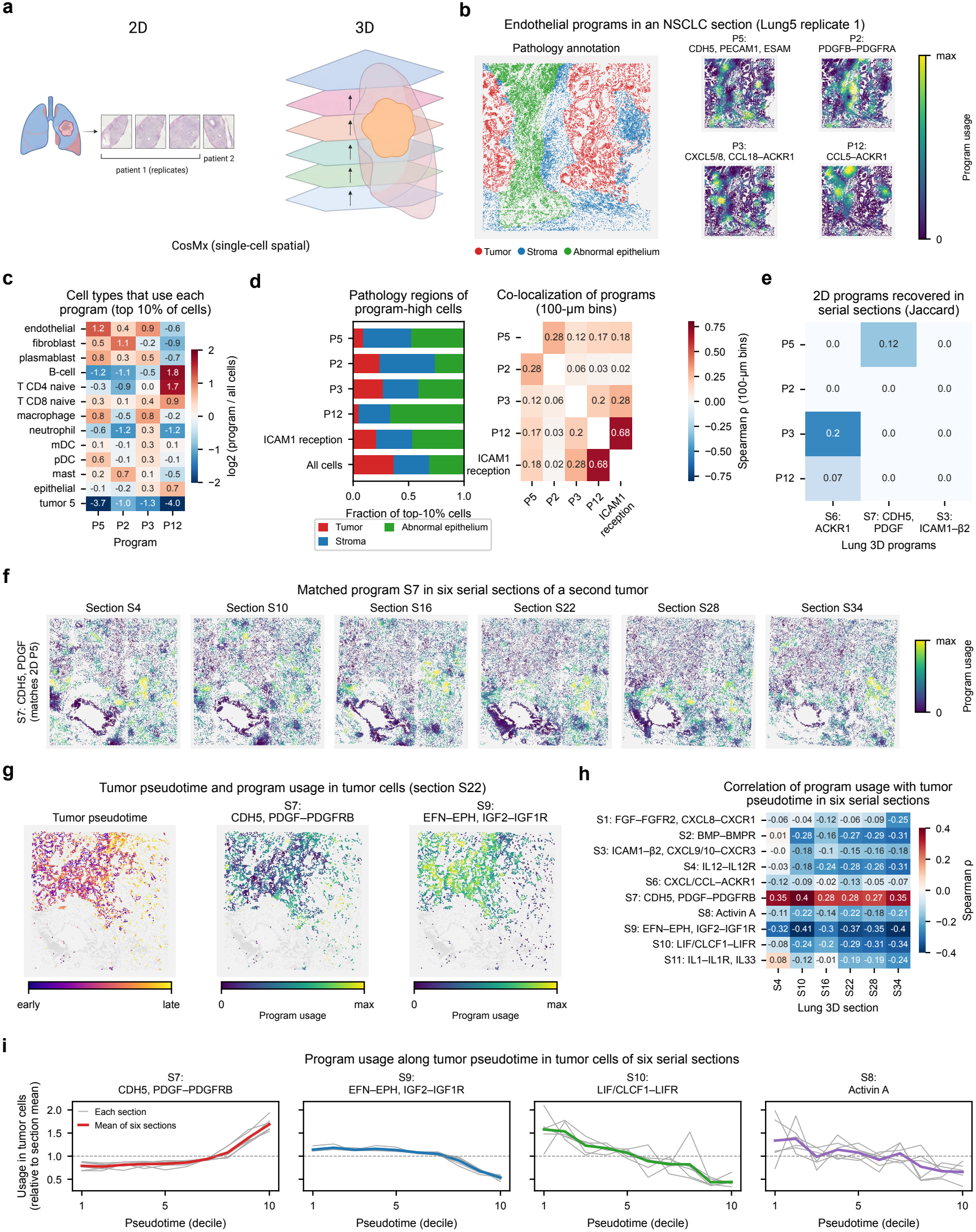
Endothelial communication programs in lung tumors. **(a)** Study design. NSCLC sections profiled by CosMx (2D) and six serial sections of one lung tumor (3D). **(b)** Pathology annotation of Lung5 replicate 1 and usage of four endothelial programs, P5 (CDH5, PECAM1, ESAM), P2 (PDGFB–PDGFRA), P3 (CXCL5/8, CCL18–ACKR1) and P12 (CCL5–ACKR1). Color scales run from 0 to the 99th percentile of each program. **(c)** log_2_ enrichment of each cell type among program-high cells relative to all cells. Tumor 5, tumor cell type of the original annotation. **(d)** Left, share of program-high cells, and of the 10% of cells receiving the most ICAM1 signal (ICAM1 reception), in each pathology region, with all cells for reference. Right, Spearman correlation between programs of mean usage in 100-*μ*m bins with at least five cells. **(e)** Jaccard index of core LR pairs between the 2D programs and three serial-section programs (S6, S7 and S3). **(f)** Usage of S7 (CDH5, PDGF–PDGFRB), matched to P5 in **e**, in the six serial sections, drawn at the same scale. **(g)** EMT pseudotime of tumor cells from the original study (left) and usage of S7 (middle) and S9 (EFN–EPH, IGF2–IGF1R, right) in tumor cells of section S22, with other cells in grey. **(h)** Spearman correlation between program usage and pseudotime in tumor cells of each serial section. S5 is not shown (Methods). **(i)** Usage of S7, S9, S10 (LIF/CLCF1–LIFR) and S8 (Activin A) in tumor cells across deciles of pseudotime, relative to the section mean. Grey lines, individual sections. Colored lines, mean of six sections.

We first characterized the cell-type associations of these programs. For each program, we compared the cell-type composition of program-high cells with that of the overall cell population and quantified the differences using log_2_ enrichment, with positive values indicating over-representation among program-high cells (Fig. 4c). The junctional program was enriched in endothelial cells (1.2), consistent with the broad expression of CDH5 and PECAM1 across endothelial populations ^44^, whereas the PDGF program was enriched in fibroblasts (1.1). The two ACKR1 programs, however, showed distinct cell-type associations. P3 was enriched in endothelial cells (0.9), whereas P12 was enriched in B cells and naive CD4 T cells (1.8 and 1.7, respectively) and markedly depleted from tumor cells ( −4.0). This distribution is consistent with the established role of CCL5, the ligand of P12, in promoting T-cell infiltration into tumors ^48^. Thus, the separation of these programs distinguished venular endothelial populations from lymphocyte-rich regions.

We next examined the spatial distributions of these programs relative to tumor compartments (Fig. 4d). Among P12-high cells, 67% were located in abnormal epithelium, which contained only 31% of all cells, whereas 5% were located in tumor nests, which accounted for 37% of all cells. To assess whether P12 was spatially associated with lymphocyte adhesion, we compared its usage with the ICAM1 signal received by each cell. ICAM-1 binds the lymphocyte integrin LFA-1 (*α*_*L*_ *β*_2_) ^49^. Because ICAM1 pairs were not included among the core LR pairs of any program, this comparison provided an independent assessment of their spatial association. Across 100-*μ*m bins, P12 usage was strongly correlated with ICAM1 reception (Spearman *ρ* = 0.68), whereas the other endothelial programs showed substantially weaker correlations (*ρ* ≤0.28). A joint analysis of four sections from two patients yielded consistent results, with the chemokine–ACKR1 program enriched in abnormal epithelium and depleted from tumor nests (Extended Data Fig. 2a,b).

To evaluate program reproducibility, we investigated whether similar programs could be independently identified in six serial sections from a second tumor. ComProg identified 11 programs, designated S1–S11, of which S5 was excluded from subsequent analyses because its loadings were inconsistent across repeated factorizations (Methods). To distinguish program identifiers from section labels, individual sections are denoted separately, for example, as section S22. We quantified program similarity using the Jaccard index of their core LR pairs, calculated as the number of shared core pairs divided by the total number of distinct core pairs across two programs, ranging from 0 (no overlap) to 1 (identical sets). Two of the four endothelial programs had corresponding programs in the serial sections (Fig. 4e). The chemokine–ACKR1 program P3 matched S6, sharing CCL18, CXCL5 and CXCL8–ACKR1 (Jaccard index 0.20), whereas the junctional program P5 matched S7, sharing CDH5 and ESAM (0.12). These correspondences were observed despite the datasets originating from different patients. Because the six serial sections were factorized jointly, each program had a usage score in every section. S7 exhibited a consistent spatial distribution from the first section to the last (Fig. 4f), and program–niche associations were similarly consistent across all six sections (Extended Data Fig. 2c,d). These findings indicate that the identified programs and their spatial associations were reproducible across the profiled sections.

Finally, we investigated how program usage varied with tumor cell progression across the serial sections. The original study characterized tumor cells along an epithelial-to-mesenchymal transition (EMT) pseudotime trajectory ^47^, which we used to examine associations between program usage and tumor cell state within each section. The vascular program S7 combined the endothelial junctional pairs shared with P5 and PDGF signaling, which contributes to pericyte recruitment to blood vessels ^50^. S7 usage increased along EMT pseudotime in all six sections (Spearman *ρ* 0.27–0.40), whereas most other programs, including S9 (EFN–EPH, IGF2–IGF1R) and S10 (LIF/CLCF1–LIFR), showed decreasing trends (Fig. 4g–i). Together, these results demonstrate that ComProg distinguishes endothelial communication programs sharing a common receptor but associated with distinct cellular populations, identifies corresponding programs across independent tumors, and reveals a vascular program whose usage increases along the EMT trajectory.

### A venular chemokine–ACKR1 program distinguishes the responder before immune checkpoint blockade

Response to immune checkpoint blockade (ICB) is closely linked to lymphocyte infiltration into tumors, with tumor high endothelial venules (HEVs) and tertiary lymphoid structures (TLS) associated with treatment response ^51–53^. To investigate whether communication programs differed according to ICB response, we applied ComProg to gastric cancer Visium sections from one responder (P14) and two non-responders (P8 and P11), each sampled before, during and after treatment, comprising nine sections in total (Fig. 5a,b). ComProg identified 12 communication programs across these sections (Fig. 5d). Given the limited cohort size, we focused on differences for which the responder fell outside the range observed in both non-responders, treating these findings as preliminary observations requiring validation in larger cohorts.

**Fig. 5.**
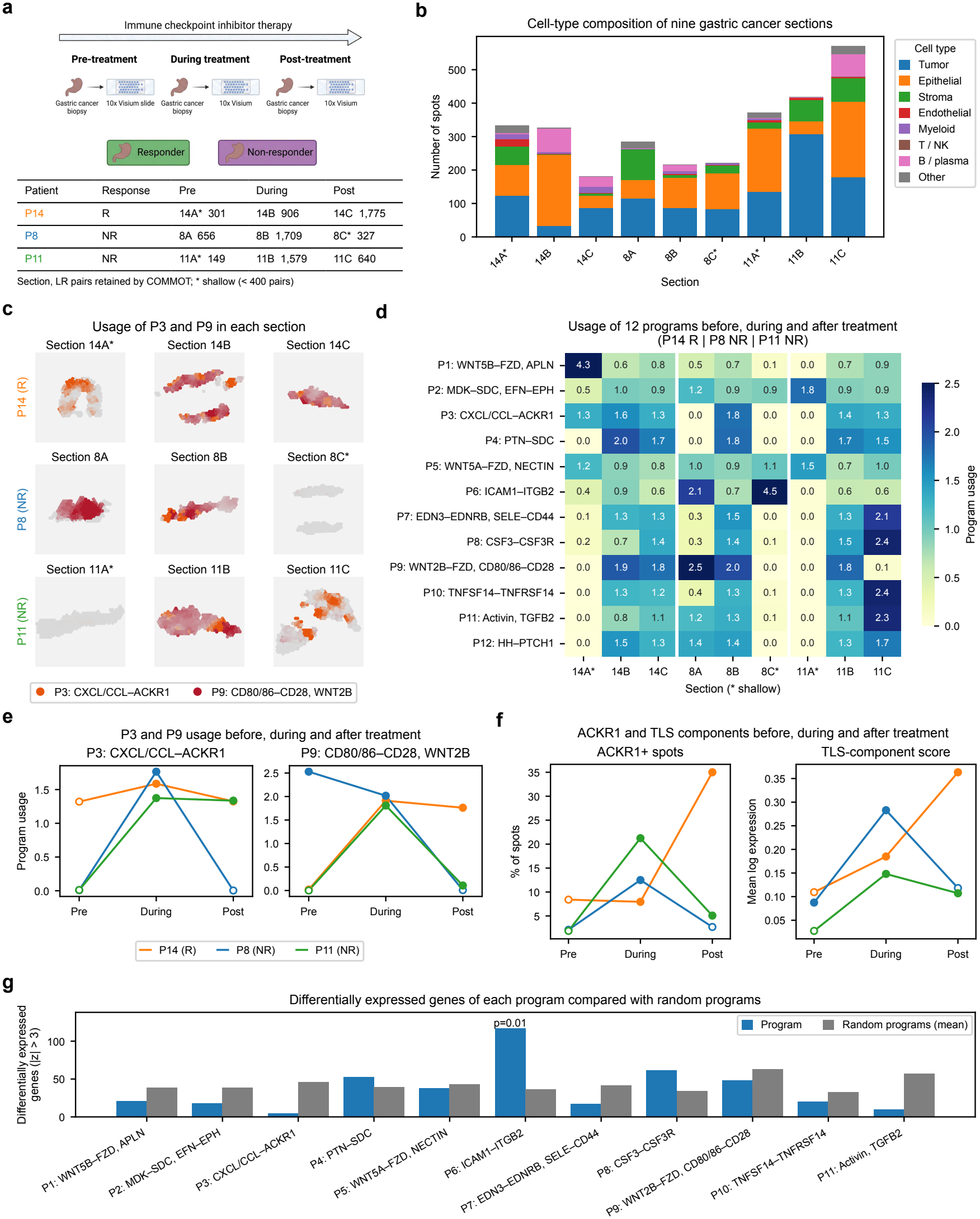
Communication programs in gastric cancer under immune checkpoint blockade. **(a)** Study design. Gastric cancer biopsies from one responder (R, P14) and two non-responders (NR, P8 and P11) were profiled by Visium before (A), during (B) and after (C) treatment. The table lists the number of LR pairs retained by COMMOT in each section. Asterisks, shallow sections with fewer than 400 pairs. **(b)** Number of spots in each section, by cell type. **(c)** Usage of the chemokine–ACKR1 program (P3, orange) and the CD28 program (P9, CD80/86–CD28 and WNT2B–FZD, red). Rows, patients. Columns, treatment stages. **(d)** Mean usage of the 12 programs in each section, scaled to a mean of 1 over all spots of the dataset. **(e)** Usage of P3 and P9 in each patient over treatment. **(f)** Percentage of ACKR1^+^ spots (left) and mean expression of the TLS components *CXCL13, MS4A1, CR2* and *LTB* (right) in each section. In **e** and **f**, open circles mark shallow sections. **(g)** Number of differentially expressed genes ( |*z*| *>* 3) of each program (blue) and mean for 200 random programs that carry a similar amount of signal (grey), after removing the mean of spots of the same section, cell type and niche (Methods). P12 could not be tested. *P* values are shown where *P <* 0.05.

Before treatment, the chemokine–ACKR1 program (P3) was detected in the responder (usage 1.3, relative to a dataset mean of 1) but absent in all the non-responder sections (usage 0.0) (Fig. 5c–e).Notably, P3 was detected in the responder section 14A despite its relatively low sequencing depth, with fewer than 400 LR pairs retained by COMMOT, but was absent from the more deeply sequenced non-responder section 8A. This suggests that the absence of P3 in non-responders cannot be explained by sequencing depth alone. ACKR1 binds a broad range of inflammatory chemokines ^54,55^ and is expressed on post-capillary venules, which give rise to tumor HEVs in mouse tumor models and provide a route for lymphocyte entry into tumors ^43,51^. Given this association with venular and lymphoid organization, we further examined ACKR1 expression and TLS abundance after treatment. We quantified ACKR1 expression and calculated a TLS score based on four markers used in previous studies: the B-cell chemokine *CXCL13*, the B-cell marker *MS4A1* (CD20), *CR2* (CD21) and lymphotoxin-*β* (*LTB*) ^56,57^. After treatment, ACKR1 was detected in 35% of spots in the responder, compared with 5% and 3% in the two non-responders, while the TLS score was threefold higher (Fig. 5f and Extended Data Fig. 3b). We further assessed the spatial associations between P3 and venular and lymphoid features. Within each of the six sections in which P3 was detected, higher P3 signal was associated with higher TLS, venular-gene and T-cell scores (Spearman *ρ* 0.09– 0.61, 0.11–0.36 and 0.05–0.50, respectively), as well as lower tumor-epithelium scores in five of the six sections (Extended Data Fig. 3a). Thus, P3 marked venular and lymphocyte-rich regions in every patient in which it was detected, although the correlations were weak in several sections. These findings are consistent with the reported enrichment of SELP^+^ACKR1^+^ HEV cells in gastric cancers with abundant intratumoral TLS ^58^.

A similar treatment-associated pattern emerged for the CD80/86–CD28 program (P9). Although present in all three patients during treatment, P9 persisted after treatment only in the responder, with a usage score of 1.8 in section 14C compared with 0.1 in the deeply sequenced non-responder section 11C (Fig. 5d,e). CD80 and CD86 bind the T-cell costimulatory receptor CD28^59,60^, whose signaling is required for exhausted CD8 T cells to respond to PD-1 blockade ^61^.

We next investigated whether reception of these communication programs was associated with transcriptional responses. The receiver model could not be applied to this dataset because each Visium spot contains multiple cells and each section comprises only a few hundred spots. Instead, we adapted the response analysis to directly compare measured gene expression between spots with strong and weak program reception within the same section, cell type and niche. Differentially expressed genes were identified using a threshold of |*z* |*>* 3 after combining sections. To establish a null reference, we repeated the analysis using random programs composed of LR pairs carrying comparable amounts of signal (Fig. 5g). Among the 11 testable programs, only the ICAM1–*β*_2_ integrin program (P6) yielded more differentially expressed genes than random programs (117 versus 37; *P* = 0.01), consistent with the interaction between ICAM-1 and the T-cell integrin LFA-1^49^. In contrast, the chemokine–ACKR1 program could be evaluated only in section 14C, where it was associated with 5 differentially expressed genes compared with 46 for random programs. This observation is consistent with the non-signaling role of ACKR1, although evidence from a single section is insufficient to establish the absence of a program-associated transcriptional response. Together, these results indicate that communication programs within the same tissue differed in their associations with transcriptional responses. The venular chemokine program distinguished the responder from both non-responders before treatment without a detectable expression response, whereas the ICAM1–*β*_2_ integrin program was accompanied by one.

## Discussion

In this study, we developed ComProg, a framework that organizes spatially inferred CCC into communication programs and identifies the transcriptional responses associated with each program in receiver cells. In a kidney injury time course, ComProg identified a single injury-induced chemokine program whose spatial distribution shifted from the damaged medulla to fibro-inflammatory regions during repair. In lung tumors, it distinguished two venular chemokine programs that share a receptor, and endothelial programs recurred in serial sections of a second tumor. In gastric cancer treated with ICB, a venular chemokine program distinguished the responder from both non-responders before treatment.

By reducing hundreds of LR pairs to a smaller set of interpretable units, communication programs enable comparisons across tissue sections, time points and patients, providing a framework for clinical analyses, as illustrated by the gastric cancer cohort. Before treatment, the chemokine–ACKR1 program was detected only in the responder but showed no detectable transcriptional response in the single section available for testing. In contrast, the ICAM1–*β*_2_ integrin program was associated with a detectable response. Programs of the former type may serve as markers of tissue organization and facilitate patient stratification, whereas those associated with transcriptional responses may represent candidates for therapeutic targeting or experimental perturbation. However, these findings are based on a single responder and require validation in larger cohorts sampled before and during treatment, as well as across other diseases and therapeutic settings. Given the limited availability of spatially profiled clinical cohorts, the core LR pairs and response genes of individual programs could also be evaluated in bulk transcriptomic datasets and associated with clinical outcomes. Such analyses, however, would provide only an approximation of program usage, which ComProg derives from spatially resolved signaling information.

Communication programs also reveal signaling patterns that are not readily captured by LR-level scores. This was evident in the kidney, where Nrg1–Erbb4 signaling was inferred across multiple cell types, but associated transcriptional responses were confined to TAL and DCT cells. In lung cancer, program-level analysis further distinguished two communication programs that shared the ACKR1 receptor but were associated with distinct cellular populations. The former finding highlights the importance of assessing receiver responses within the same cell type and spatial niche, whereas the latter demonstrates the value of organizing LR interactions into programs. These distinctions cannot be fully captured by scoring individual LR pairs or aggregating signaling activity by cell type alone. As ComProg operates on LR-level signaling estimates, it can be integrated downstream of other spatial CCC inference methods. We anticipate that its application across diverse biological contexts will identify additional communication programs associated with specific diseases, disease stages and treatments.

ComProg remains subject to limitations arising from transcript-based CCC inference and the static nature of spatial transcriptomic data. Transcript abundance does not necessarily reflect protein abundance ^62^ or confirm ligand–receptor binding ^5^, while segmentation errors in imaging-based platforms can confound the analysis of neighboring cells ^63^. Spatial datasets with matched RNA and protein measurements ^62^ could enable signaling inference based on protein abundance. Furthermore, each tissue section captures a single time point, making it difficult to establish the temporal order of signaling and transcriptional responses. Increased signal reception may instead reflect injury-induced receptor expression, as observed for Cd44 in injured tubules ^42^. Time-course studies, such as the kidney injury series analyzed here, may help clarify the temporal relationships among receptor expression, signaling activity and downstream transcriptional responses.

In summary, ComProg transforms LR-level maps of spatial CCC into a small number of communication programs that can be compared across tissues, time points and patients, and links each program to associated transcriptional responses in receiver cells. We anticipate that such programs will serve as testable units of tissue signaling, with potential applications in patient stratification and the prioritization of therapeutic targets.

## Methods

### Overview of ComProg

ComProg takes cell-level ligand–receptor (LR) signaling estimates from a spatial cell–cell communication (CCC) inference method, here COMMOT, as input and addresses two complementary questions. The first is which communication processes operate within a tissue. To identify these processes, Layer 1 groups LR pairs with redundant signaling profiles into blocks and applies non-negative matrix factorization (NMF) to the resulting cell-by-block signal matrix. NMF identifies recurring combinations of blocks that define communication programs and assigns each cell a usage score for each program. The second question is which receiver cells exhibit transcriptional responses associated with these programs. Layer 2 uses a receiver model to predict the expression of non-LR genes in each cell from its incoming signals, organized by program. The contribution of each program to predicted gene expression is quantified by removing its signals from the model input and comparing the resulting predictions with those obtained by removing matched random signals. Response genes are identified by comparing program contributions between receiving and non-receiving cells with similar cellular and spatial contexts, using synthetic negative-control genes to establish significance thresholds. The following sections describe the datasets, notation, COMMOT inference, both layers of ComProg, response-gene identification and controls, downstream analyses, parameter selection, and statistical and computational procedures.

### Datasets

#### Mouse kidney ischemia–reperfusion injury

Kidneys from mice subjected to bilateral ischemia–reperfusion injury (IRI) and from sham-operated controls were profiled with Xenium (10x Genomics, 300-gene panel, of which 299 genes were present in the released data) at six time points (sham, 4 h, 12 h, day 2, day 14 and week 6), with the left and right kidneys of one mouse as two technical replicates at each time point ^22^ (GEO GSE269719). Sham kidneys were collected 14 days after surgery. One 2,000× 2,000-*μ*m window per section was analyzed (12 sections, 318,987 cells), and cell types and nine spatial niches (CN0–CN8) were taken from the original annotation. Expression in the published files was stored as log (1 +counts per 100) per cell, and for COMMOT, raw counts were normalized to log (1 +counts per 10^4^). These data are shown in Fig. 2, Fig. 3 and Extended Data Fig. 1.

#### Non-small-cell lung cancer sections

CosMx (NanoString) sections Lung5_Rep1–Lung5_Rep3, three serial sections of one tumor, and Lung9_Rep1, a section of a second tumor, were taken from the public NanoString release of the dataset described in ref. ^46^ (960 genes in the released data), together with the cell-type annotation and pathology regions (tumor, stroma and abnormal epithelium) provided in that release. For each section, the cells in which COMMOT was run (18,817–27,814 per section and 85,633 in total) were matched to the release by global pixel coordinates. These data are shown in Fig. 4a–e and Extended Data Fig. 2.

#### Lung cancer serial sections

Six serial CosMx sections of one non-small-cell lung cancer (S4, S10, S16, S22, S28 and S34, 960 genes), which the original study had affine-aligned to S4 with STIM ^64^, were used with their cell-type and niche annotations and the EMT pseudotime of tumor cells ^47^. A shared window of 13,000 ×13,000 px (about 22,000 cells per section) was analyzed. These data are shown in Fig. 4a,e–i and Extended Data Fig. 2.

#### Gastric cancer under immune checkpoint blockade

The gastric cancer dataset, generated with the 10x Visium platform, consists of tissue sections from three patients (patients 8, 11 and 14) collected at three treatment stages, before (A), during (B) and after (C) immune checkpoint blockade. Patients 8 and 11 were non-responders and patient 14 was a responder. Each section contains 180–571 spots, with measurements for 18,085 genes. Spot cell types were annotated with RCTD ^65^ using reference data, and epithelial spots called aneuploid by CopyKAT ^66^ were relabeled as tumor. Niches were obtained with NicheCompass ^67^. COMMOT retained 149–327 LR pairs in three shallow sections (11A, 14A and 8C), compared with 640–1,775 in the other six (Fig. 5a). These data are shown in Fig. 5 and Extended Data Fig. 3.

The kidney and lung datasets were used as published, with the authors’ cell-type and niche annotations and without further quality-control filtering. The number of cells or spots and the number of LR pairs retained by COMMOT in each section are listed in Supplementary Table 1.

#### Notation

Scalars are written in italic, vectors in bold lower case and matrices in bold upper case, and vectors are column vectors. ⊙ denotes element-wise multiplication, fraction bars between matrices denote element-wise division, ∥·∥_*F*_ is the Frobenius norm and 1[·] is the indicator function. Cells are indexed by *i* (receiver) and *j* (sender), LR pairs by *p*, tokens by *t*, redundancy blocks by *b*, programs and other readout units by *k*, genes by *g* and cell types by *τ*, and *τ (i), η (i)* and *σ (i)* are the cell type, niche and section of cell *i*.

#### Cell–cell communication inference

LR communication was inferred with COMMOT (v.0.0.3) ^5^ using the mouse or human CellChatDB ^3^ according to the species of each dataset, including all signaling categories and heteromeric receptor complexes. For each of the *n*_LR_ LR pairs, COMMOT returns a matrix 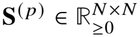 over the *N* cells, in which 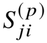 is the signal sent by cell *j* to cell *i*. The signals that each cell sends and receives on pair *p*,

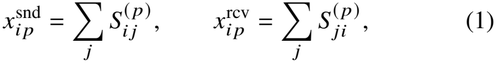

define 2*n*_LR_ sending and receiving tokens per cell (autocrine transport included), whose values we write *x*_*it*_ . The edges of cell *i* are the sender–pair combinations with 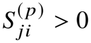 and *j* ≠ *i* (autocrine transport excluded), and their multiset is ℰ_*i*_.

COMMOT was run on log (1 +counts per 10^4^) for each section separately. The distance threshold was 50 *μ*m for the kidney and lung sections and 200 *μ*m for the gastric cancer sections (Visium coordinates were converted to *μ*m from the 55-*μ*m spot diameter), and LR pairs were kept if expressed in at least 1% (kidney and lung) or 5% (gastric cancer) of cells. When sections were pooled, an LR pair was kept if COMMOT retained it in at least half of the sections (kidney, gastric cancer and lung serial sections), whereas for the four NSCLC sections the union of pairs was used.

#### ComProg Layer 1: communication programs Redundancy blocks

Many LR pairs in CellChatDB share a ligand or a receptor subunit and therefore carry highly similar signals. To avoid representing the same signal more than once, such pairs were merged into redundancy blocks. For each cell and LR pair we summed the two tokens, 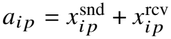, and computed the Pearson correlation corr 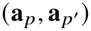 between pairs across cells, where 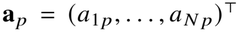. Pairs were connected when corr 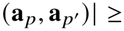 0.8, or when they shared the ligand and at least one receptor subunit (CellChatDB lists every receptor complex of a ligand as a separate pair). Connected components of this graph defined redundancy blocks. Blocks containing pairs of an excluded pathway were removed as a whole, together with their edges. In gastric cancer, the extracellular-matrix pathways AGRN, collagen, FN1, HSPG, laminin, tenascin and THBS were excluded, and no pathway was excluded in the other datasets.

#### Neighborhood block profiles

The communication environment of each cell was summarized from the block signals of its sender cells. Each block was normalized within its section to prevent blocks with large absolute signals from dominating the factorization. The flux of block *b, f*_*ib*_ = ∑_*p∈ b*_ *a*_*ip*_, was divided by its mean over the cells of the same section, 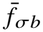, and averaged over each cell’s incoming edges, a mean aggregation over neighbors ^68^:

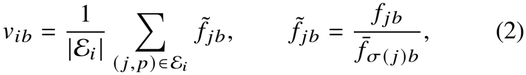

where a sender is counted once for each pair on which it signals to *i*. Cells with | ℰ_*i*_ | ≥ 10 were retained, and up to *N*_*V*_ = 2,500 of them were sampled to fit the factorization. Blocks detected (nonzero) in fewer than 5% of these cells were labeled rare.

Blocks detected in at least 90% of them with a coefficient of variation of at most 0.4 were labeled ubiquitous and kept as separate readout units. The remaining *B* blocks entered the factorization.

#### Non-negative matrix factorization

NMF was used to identify recurring combinations of blocks across cells. Because all entries are non-negative, the profile of each cell is represented as an additive mixture of programs, allowing each program to be interpreted as a set of blocks that are used together. The cells × blocks matrix 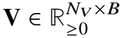 was factorized as **V** ≈**UG**, with 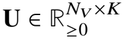 the program usage of each cell and 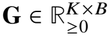 the block loadings of each program ^69^, by solving

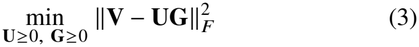

with the multiplicative updates of Lee and Seung ^70^, written here for cells in rows:

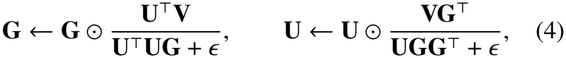

where *ϵ* = 10^−10^ avoids division by zero ^71^. Entries of **U** and **G** were initialized uniformly on (0, 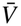 ), where 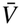 is the mean entry of **V**, and updated for 400 iterations, **G** first. For each rank *K ∈{*4, …, 12} the factorization was run *R* = 30 times with different seeds. These updates are non-increasing in the objective, although convergence to a stationary point is not guaranteed ^71^.

#### Rank selection

The number of programs, *K*, was selected based on the stability of cell-to-program assignments across random initializations. Following the consensus approach of Brunet et al. ^72^, applied here to cells, run *r* assigns cell *i* to program 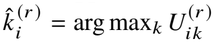, and the consensus matrix is

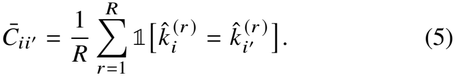

The cophenetic correlation *ρ*_*K*_ was the Pearson correlation between 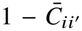 and the cophenetic distances of average-linkage clustering on 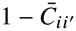 . We selected the largest *K* with *ρ*_*K*_≥ 0.9 at which every program retained at least one core block (below). If no rank met both criteria, the rank with the most programs was used.

#### Core blocks

Each program was then summarized by the blocks specifically and reproducibly assigned to it, allowing the program to be traced back to specific ligands and receptors. In the run with the lowest reconstruction error, the loadings of each program were normalized to sum to one, 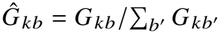 ^69^. This normalized loading corresponds to the share of loading shown for each block (Fig. 2c and Extended Data Fig. 1a). Block *b* was considered specific to program *k*^*^ (*b )*= arg max_*k*_ *Ĝ* _*kb*_ when

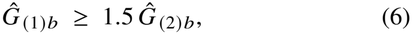

where *Ĝ*_(1) *b*_ and *Ĝ* _(2) *b*_ are its largest and second-largest normalized loadings across programs. At most 15 specific blocks with the largest margins *Ĝ* _(1) *b*_ − *Ĝ* _(2)*b*_ were kept per program. Programs of the other runs were matched to this run by the Hungarian algorithm ^73^ on the cosine similarity of their loadings. A block was designated a core block of program *k* if it was assigned to *k* in at least 60% of the *R* runs (including the reference run). Programs without a core block were removed, and all other blocks (non-specific, rare or excluded) formed a shared background unit, G0.

#### Program usage

Program usage quantifies the involvement of each cell in each program and is the quantity mapped in the figures. With **G** fixed, **U** was re-estimated for every cell with | ℰ_*i*_ | ≥ 10 by the **U** update in Eq. (4) ^69^, and the usage of program *k* by cell *i* was *u*_*ik*_ = *U*_*ik*_ ∑ _*b*_ *G*_*kb*_ (*u*_*ik*_ = 0 for cells with fewer edges). For summaries, usage was scaled to a mean of 1 over all cells of the dataset. Because the flux of each block is divided by its mean within the section (Eq. (2)), usage compared between sections reflects whether the pairs of a program are detected and how they are distributed among cells of that section, rather than the absolute signaling strength. A program was marked as not detected in a section when COMMOT retained none of its pairs there (open symbols in Fig. 2f and Fig. 5e).

#### Fitted datasets

Layer 1 was fitted on all kidney sections jointly (*K* = 9), on all gastric cancer sections jointly (*K* = 12), on the six lung serial sections jointly (*K* = 11, programs S1–S11) and on the four NSCLC sections jointly (*K* = 11, Extended Data Fig. 2a,b). For the endothelial analysis of Fig. 4b–e, section Lung5_Rep1 was factorized on its own with the rank fixed at *K* = 20, to resolve endothelial signaling into separate programs (the automatic rule selected *K* = 7), yielding 14 programs with core blocks. For the serial sections, the stability of each program was measured as the mean cosine similarity between its loadings in the reference run and those of the matched program in each other run. S5 had a stability of 0.71, below the threshold of 0.8, and was excluded from further analysis. For the gastric cancer sections, the selected rank, *K* = 12, was the largest rank tested (*ρ*_12_ = 0.905).

#### ComProg Layer 2: receiver model

Layer 2 was trained only on the kidney dataset.

#### Targets

The receiver model was trained to predict expression differences among cells sharing the same section, cell type and niche, preventing a program from improving the prediction simply by encoding cell identity or spatial location. Consequently, response genes depend on the cell-type annotation, whose accuracy in spatial transcriptomics is lowest for subtypes and for injury and repair states ^74^. Genes in CellChatDB (ligands and receptors, with complexes split into subunits) were removed. For each remaining gene, the log-normalized expression *e*_*ig*_ was residualized against its mean *ē*_*g*_(·) in the cell’s section, cell type and niche and then scaled:

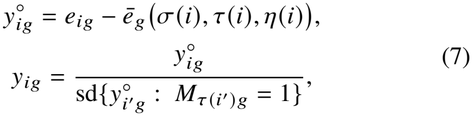

using the section and cell-type mean for groups of fewer than 20 cells. Genes with sd_*i*_ 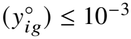were removed first. Each cell type was scored only on genes it expresses,

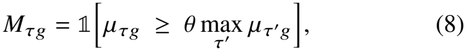

where *μ*_*τg*_ is the mean of *e*_*ig*_ over cells of type *τ* and *θ* = 0.25. Thirty synthetic genes were appended to the targets. These comprised the 20 negative-control genes described below, which form the null set of Eq. (18), and ten genes that followed the received flux of selected LR pairs, which were used only to monitor training and were not analyzed further.

#### Inputs

For each cell, the model input comprises the signals sent and received on every LR pair, the signals from its strongest senders and the cell-type composition of its neighborhood. Tokens and the flux from sender *j* to receiver *i* on pair *p*, 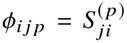, were transformed as

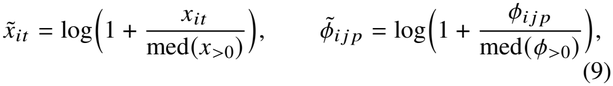

where med (*x*_*>*0_) and med (*ϕ*_*>*0_) are the medians of the positive values. For each receiver *i*, the set *J(i)* of at most 32 senders with the largest total flux ∑_*p*_ *ϕ*_*i j p*_ was kept. The context vector **c**_*i*_ contained the cell-type fractions and the log cell count within 25, 50 and 100 *μ*m (up to 300 nearest neighbors).

#### Program tokens and attention

Each program is represented as a separate token, allowing one program to be removed from the input while the others remain unchanged. Within each program, an attention step allows the receiver to weight the signals from its different senders. Each readout unit *k* (a program, G0 or a ubiquitous block) has a token set *T*_*k*_ and a pair set *P*_*k*_. Masking is encoded by keep indicators *κ*_*it*_ ∈ {0, 1} for the reception channel and 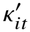 for the sending channel, and a pair is kept when both of its tokens are, *κ*_*ip*_ = *κ*_*i*,snd-*p*_ *κ*_*i*,rcv-*p*_. For receiver *i*, sender *j* ∈ *J*(*i)* and unit *k*, a neighbor token combines the flux that *j* sends to *i* on the unit’s pairs, *j* ‘s own tokens in the unit and *j* ‘s cell type:

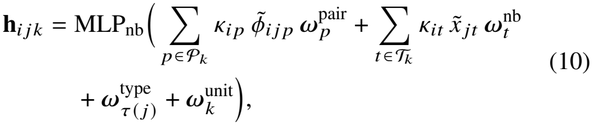

where all *ω* ∈ ℝ^*d*^ are learned embeddings, *d* = 64, and MLP(**z**) = **W**_2_ GELU(**W**_1_LN(**z**) + **b**_1_) + **b**_2_, with GELU ^75^ and layer normalization LN ^76^. The receiver attends over its senders, separately for each unit, with a query from its own cell type and a learned null key 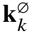 and value 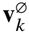 that represent receiving nothing on that unit, a learned null slot as in refs. ^77,78^:

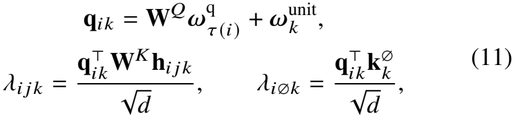

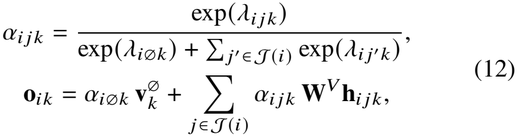

with *α*_*i*∅*k*_ defined by the same denominator (the softmax is written out over the neighbors as in ref.^79^), so that *α*_*i*∅*k*_ + ∑_*j*_ *α*_*ijk*_ = 1. Logits of padding positions were set to -∞, **W**^*Q*^, **W**^*K*^, **W**^*V*^ ∈ ℝ^*d*×*d*^ have no bias, and 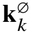 and 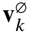 were initialized at zero. The reception token of unit *k* adds to **o**_*ik*_ an MLP of the receiver’s own receiving tokens in the unit (weighted by *κ*_*it*_) and two linear embeddings, of the log total kept flux that it receives on the unit and of the fraction of the unit’s tokens that are masked. The sending token of unit *k* is an MLP of the cell’s own sending tokens in the unit (weighted by 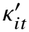) plus a linear embedding of the masked fraction. Two learned channel embeddings, 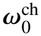 and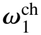, distinguish the two kinds of token, and the model uses no positional encoding.

#### Mixing and output

The program tokens are then integrated, allowing the prediction for each cell to depend on multiple programs simultaneously. The sequence **Z** formed by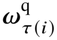, a linear embedding of **c**_*i*_, and the reception and sending tokens of all units was passed through two transformer encoder layers ^80^ in the pre-norm arrangement ^81^, **Z← Z+** MHA (LN (**Z))** and **Z← Z+** FFN (LN (**Z))**, with four heads (*d*_*k*_ = 16), a feed-forward width of 256 with ReLU and dropout of 0.1. The prediction **ŷ**_*i*_ is a linear map of the layer-normalized output at the first (cell-type) position.

#### Training

During training, parts of the input were randomly masked, enabling the model to predict expression in the absence of a program, which corresponds to the setting used when contributions are measured. The loss was the mean squared error over the genes expressed by each cell’s type,

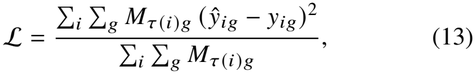

with sums over the cells of a minibatch. To match the inputs encountered at readout, input tokens were randomly masked block by block. For each training cell, nothing was masked with probability 0.15, one randomly chosen unit was masked with probability 0.35, and otherwise each block was masked independently with a rate drawn from Uniform(0, 0.5). The mask was applied to both channels with probability 0.5 and otherwise to only the reception or only the sending channel. Masked tokens are hidden inputs, not prediction targets. Each section was divided into a 6 × 6 grid of spatial blocks by coordinate quantiles. Half of all blocks, pooled across sections, were used for training and the rest were held out ( ℋ denotes the held-out cells), with a different split for each seed. Models were trained with AdamW ^82^ (weight decay 10^−4^) and a one-cycle learning-rate schedule ^83^ with a peak of 10^−3^, for 4,800 steps with 1,024 cells per batch, with three seeds.

### Program contributions and response genes

#### Contributions

To quantify the effect of a program, its signal was removed from the model input, and the resulting change in prediction was compared with that obtained after removing random blocks carrying a similar amount of signal. This comparison separates the effect of the program from the nonspecific effect of removing signal. For receiver cell *i* and target gene *g*, the contribution of program *k* is defined as

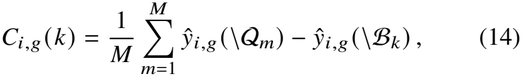

where *ŷ*_*i,g*_ (\S) denotes the predicted expression of gene *g* in cell *i* after removing the blocks in set *S* from the model input, *ℬ*_*k*_ contains the blocks assigned to program *k*, and *Q*_1_, …, *Q*_*M*_ represent *M* randomly selected block sets with comparable signaling strength. A positive contribution indicates that the program has a greater positive effect on predicted gene expression than a comparable amount of randomly selected signaling input. In the notation of this section, with *M* = 20, this contribution is written as follows. Let 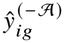 be the prediction after setting *κ*_*it*_ = 0 for all tokens of the blocks in set *A*, in the reception channel only. For held-out cells, the contribution of unit *k* to gene *g* compares removing the unit’s blocks with removing size- and flux-matched random sets of blocks Q_1_, …, Q_20_ (Fig. 1b):

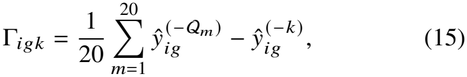

where each *Q*_*m*_ has the same number of blocks as unit *k*, drawn outside it and matched block by block on the decile of total block flux (widening to neighboring deciles when a decile was exhausted). We also recorded the corresponding increase in squared error, 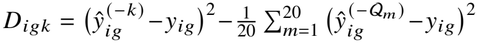.

### Dose–response

Within groups of comparable cells, the contribution of each program was related to the amount of program signal received by each cell. A gene was considered responsive to a program when its contribution was higher in cells receiving the program than in comparable non-receiving cells. Because many cells in each group received none of the program, the slope defined below primarily reflects this difference. The dose received by cell *i* on unit *k* was 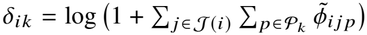 . For each receiver cell type *τ* and niche *η* (cells with unassigned niches excluded), let *ℐ* = {*i ∈ ℋ* : *τ( i)* = *τ, η (i)* = *η, M*_*τg*_ = 1} and *n* = |ℐ|. The dose–response of gene *g* to unit *k* was the least-squares slope

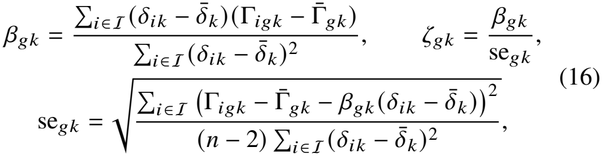

where 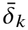 and 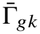 are means over *ℐ* (the group indices *τ* and *η* are dropped for brevity). We also recorded 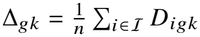. Groups with *n <* 100, or with dose variance below 10^−3^, were not tested. A contribution that increases with dose indicates that cells receiving more of the unit show higher expression of the gene than predicted by the model in its absence.

### Response genes

Because neighboring cells are not statistically independent, conventional *P* values are underestimated. Each test was therefore calibrated against the same test applied to synthetic negative-control genes. Each test (receiver cell type ×niche × program × gene, for programs only and not G0) was combined over the set *S*^′^ of seeds in which it was defined ( |*S*^′^ | ≥2) by Stouffer’s method with unit weights ^84^,

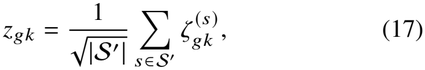

and *β*_*gk*_ and Δ_*gk*_ were averaged across seeds. *P* values were calibrated empirically, with the +1 correction that keeps empirical *P* values above zero ^85^, against the set *Z*_0_ of |*z*| values of the same tests of the 20 synthetic negative-control genes (*N*_0_ = |*Z*_0_| = 21,020 in the kidney data):

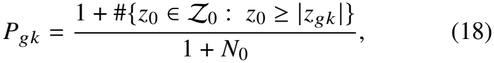

and adjusted by the Benjamini–Hochberg procedure ^86^ over all tests of real genes. A gene was defined as a response gene of a program in a receiver cell type when *P*_adj_ ≤ 0.1 and, in every seed, 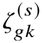 had the sign of *z*_*gk*_ and 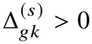. Response genes were classified as upregulated or downregulated according to the sign of the seed-averaged *β*_*gk*_, which is shown as the effect size (Fig. 3e). Genes that were response genes of at least four programs were labeled generic. Fig. 3a counts, for each program and receiver cell type, the response genes that are not generic.

### Received versus not received

For maps and bar plots (Fig. 1b and Fig. 3c,d), Γ_*igk*_ of each cell was averaged over the seeds in which the cell was held out. Within each receiver cell type and niche, cells were split into those receiving the program (*δ*_*ik*_ *>* 10^−6^) and those not receiving it, and the mean Γ_*igk*_ of non-receiving cells was subtracted from each cell. Bars show the mean of each group with 95% bootstrap confidence intervals (200 resamples), and “Controls” is the mean over the synthetic negative-control genes. Fig. 3c shows, for TAL and DCT cells of section Day 14 L, the mean of this difference over the program’s non-generic upregulated response genes, with negative values set to zero.

### Measured expression of response genes

To assess whether the response of TAL cells to the Nrg1– Erbb4 program was supported by the measured data rather than generated by the model, we used the model targets defined in Eq. (7), namely the measured expression of *Slc12a1* centered within section, cell type and niche and scaled to unit standard deviation. Across all 12 sections, TAL cells of the loop of Henle niche (33,743 cells) were split into those that received the program (*δ*_*ik*_ *>* 10^−6^) and those that did not, and the difference between the group means was reported. To compare spatially proximate cells, each section was divided into 100-*μ*m squares, the same difference was computed within every square that contained TAL cells of both groups (1,790 squares), and the differences were averaged with weights equal to the number of TAL cells in each square.

### Synthetic negative controls

Negative-control genes provide a null distribution that shares the spatial structure of real genes but is unrelated to signaling. They were added to the targets and processed identically to real genes. The 20 negative-control genes form the null set of Eq. (18). Ten had a niche-dependent mean, *y*_*ig*_ = *γ*_*η*(*i*)*g*_ + *ξ*_*ig*_ with *γ*_*ηg*_ ∼*N*(0, 0.7^2^) and *ξ*_*ig*_ ∼*N*(0, 1) . Ten followed a smooth random spatial field, drawn independently within each section from *n*_RF_ = 200 random Fourier features ^87^,

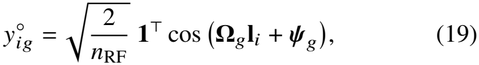

where **l**_*i*_ *∈*ℝ^2^ is the location of cell *i*, cos acts element-wise, **1** is a vector of ones, the rows of 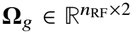 are drawn from *N(***0**, *l*^−2^**I**_2_), the entries of 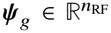 from Uniform(0, 2*π*), and *l* = 100 *μ*m. This approximates a Gaussian process with covariance exp(−∥ **l**− **l**^′^ ∥ ^2^/2*l*^2^). The field was centered within section, cell type and niche and scaled to unit variance, and *N* (0, 1) noise was added.

### Analyses of programs

#### Kidney program location and marker genes

These analyses characterize the spatial distribution of each kidney program, its changes over time and the cell populations associated with each program. Program-high cells were defined as the top 10% of cells by program usage, using a single threshold across all 12 sections. For P9, the niche composition of program-high cells was compared with that of all cells of the same time point, with the left and right kidneys pooled (Fig. 2g). For each program, genes of the program’s own core LR pairs were removed, and program-high cells were compared with all other cells by the two-sided Wilcoxon rank-sum test in scanpy (v.1.11.5) ^88^ (rank_genes_groups with method=“wilcoxon”) with Benjamini–Hochberg adjustment. The five genes with the highest scores among those with *P*_adj_ *<* 0.05 and positive log_2_ fold change are shown (Fig. 2h). For Agt and Agtr1a, mean expression in the cortical proximal-tubule niche (CN2) of each section was divided by the mean of the two sham sections (Extended Data Fig. 1b). These analyses are shown in Fig. 2d–h and Extended Data Fig. 1.

#### NSCLC endothelial programs

For each Lung5_Rep1 program, the 10% of cells with the highest usage were compared with all cells for their cell-type composition, shown as log_2_ of the share of each type among these cells (plus 10^−3^) over its share among all cells (Fig. 4c), and for their pathology region (Fig. 4d). ICAM1 reception was defined as the flux received by each cell on the ICAM1–*β*_2_ integrin pairs, which were not a core block of any program, and was analyzed in the same way. Spatial co-localization was measured by dividing the section into 100-*μ*m bins, keeping bins with at least five cells (351 bins), averaging usage within each bin and computing Spearman’s *ρ* between programs with SciPy (v.1.15.3) ^89^ (`stats.spearmanr`), and no significance test was applied. For the joint analysis of the four NSCLC sections (Extended Data Fig. 2b), program-high cells were defined as the 10% of cells with the highest usage within each section, and the enrichment of a program in a pathology region was log_2_ of the share of that region among program-high cells over its share among all cells, each plus 10^−3^, with the four sections pooled.

#### Matching of programs between sections

To assess whether programs recurred in an independent dataset, programs were compared based on their core LR pairs. Programs of Lung5_Rep1 were compared with the lung serial-section programs by the Jaccard index of their sets of core LR pairs, 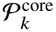 for Lung5_Rep1 program *k* and 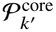 for serial-section program *k*^′^ (Fig. 4e):

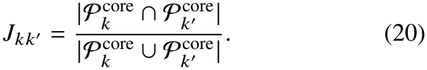

For S7, usage in each serial section was mapped with a color scale running from 0 to the 99th percentile of usage over all six sections, allowing direct comparison across sections (Fig. 4f).

#### Serial-section programs along tumor pseudotime

Within the tumor cells of each section, program usage was correlated with the EMT pseudotime of the original study ^47^ by Spearman’s *ρ* (Fig. 4h). Tumor cells of each section were divided into deciles of pseudotime rank, and the mean usage in each decile was divided by the section mean (Fig. 4i). These analyses are shown in Fig. 4g–i and Extended Data Fig. 2c,d. The enrichment of a serial-section program in a three-dimensional niche (Extended Data Fig. 2c) was computed within each section as log_2_ of the mean usage of the program in the niche over its mean usage in the section, for niches with at least 200 cells in that section, and was then averaged across sections.

#### Gastric cancer spot-level response

Because Visium spots contain mixtures of cell types and each section contains too few spots for the receiver model, response genes were tested without the model (Fig. 5g). Targets were the 1,500 most frequently detected genes other than ligands and receptors, as log(1 + counts per 10^4^), residualized within section, dominant cell type and niche as in Eq. (7). Within each section, each gene was further regressed on the spot’s mean residual across genes (depth) and on the cell-type fractions of its 20 nearest spots (composition). The dose of a program was 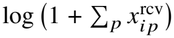 over its core pairs. Within each section *σ* with at least 30 spots receiving the program, spots in the top and bottom tertiles of dose (at least 20 each, *n*_*σ*_ in total) were compared by the two-sided Welch’s *t*-test, and the test statistics *ζ*_*gσ*_ were combined across sections by the weighted Stouffer method, with weights equal to the square root of the sample size ^84^,

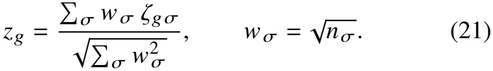

The number of genes with |*z*_*g*_| *>* 3 was compared with that for 200 random programs, each formed by the same number of LR pairs drawn from outside the program, which preserves the spatial smoothness of a flux field. The *P* value was computed as in Eq. (18), with the random programs as the null.

#### ACKR1 venules and tertiary lymphoid structure components

For each gastric cancer section, the fraction of spots with ACKR1 *>* 0 (log-normalized expression) was computed. A TLS-component score was defined here as the mean expression of CXCL13, MS4A1, CR2 and LTB, markers used to identify TLS in previous studies ^56,57,90^. A venular-gene score was defined as the mean expression of CHST4, a sulfotransferase restricted to high endothelial venules ^91^, MADCAM1, an addressin of mucosal venules ^92^, and SELE (E-selectin). Within each section in which the chemokine–ACKR1 program was detected, the flux of the program (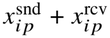 summed over its 11 pairs) was correlated with these scores and with T-cell (CD3E, CD8A and GZMK) and tumor-epithelium (EPCAM and KRT8) scores by Spearman’s *ρ*. These analyses are shown in Fig. 5f and Extended Data Fig. 3.

#### Selection of ComProg parameters

Unless otherwise stated, thresholds were set empirically and are listed here to facilitate their adjustment. For Layer 1, these were the redundancy threshold| corr| ≥0.8, at least 10 incoming edges and *N*_*V*_ = 2,500 fitted cells, the definitions of rare blocks (detected in fewer than 5% of fitted cells) and ubiquitous blocks (detected in at least 90%, with a coefficient of variation of at most 0.4), ranks 4–12 with *R* = 30 runs and *ρ*_*K*_≥ 0.9, and at most 15 specific blocks per program. For Layer 2, they were the expression-mask threshold *θ* = 0.25, at most 32 senders, context radii of 25, 50 and 100 *μ*m, and the architecture, masking schedule and optimizer settings given above. For the readout, they were 20 matched control sets, groups of at least 100 cells, *P*_adj_≤ 0.1 and the definition of generic genes as response genes of at least four programs. The rare and ubiquitous rules had no effect outside the gastric cancer data, in which one block was ubiquitous and none was rare.

The specificity ratio and core frequency were evaluated on a 2 × 2 grid (ratio 1.5 or 2 and core frequency 0.6 or 0.8). The kidney data gave nine programs at every setting, whereas the gastric cancer data gave 5–12 programs and Lung5_Rep1 gave 6–7. The rank of Lung5_Rep1 was fixed at *K* = 20 as described above.

#### Statistics and reproducibility

Unless otherwise noted, all statistical tests were two-sided. Response genes of the receiver model were assessed with empirical *P* values calibrated against synthetic negative-control genes (Eq. (18)), because spatial autocorrelation inflates parametric statistics. Program-high cells were compared with other cells by the Wilcoxon rank-sum test, which makes no assumption of normality (Fig. 2h). Gastric cancer spots with high and low dose were compared by Welch’s *t*-test, which allows unequal variances, and the per-section statistics were combined by the weighted Stouffer method (Fig. 5g). Associations between program usage and pseudotime, marker scores or other programs were assessed by Spearman’s *ρ*, because linearity could not be assumed (Fig. 4d,h and Extended Data Fig. 3a), and no significance test was applied to these correlations. *P* values were adjusted for multiple testing by the Benjamini–Hochberg procedure and are reported as *P*_adj_. In the receiver model, *n* refers to held-out cells within one receiver cell type and niche, whereas in the gastric cancer analysis, *n*_*σ*_ refers to spots within one section. The receiver model was trained with three seeds (3, 4 and 5), each with its own spatial split into training and held-out blocks, and response genes were required to agree across seeds. No data were excluded except as stated above.

#### Software and computation

COMMOT (v.0.0.3) was run in a separate Python environment. ComProg is implemented in Python with NumPy (v.2.2.6), SciPy (v.1.15.3) ^89^, scanpy (v.1.11.5) ^88^, anndata (v.0.11.4), PyTorch (v.2.4.1) and PyTorch Lightning (v.2.4.0). Hierarchical clustering and cophenetic correlations used SciPy `cluster.hierarchy.linkage` (`method=“average”`) and `cophenet`, and program matching used `optimize.linear_sum_assignment`. Receiver models were trained on a single NVIDIA RTX A6000 GPU (48 GB).

#### Figure preparation

Schematics in Fig. 1, Fig. 2a, Fig. 4a and Fig. 5a were created with BioRender. All other panels were generated with matplotlib (v.3.10.9) ^93^ and seaborn (v.0.13.2) ^94^ from the analysis outputs.

## Data availability

The mouse kidney Xenium data are available from the Gene Expression Omnibus under accession GSE269719 (https://www.ncbi.nlm.nih.gov/geo/query/acc.cgi?acc=GSE269719) ^22^. The CosMx non-small-cell lung cancer dataset is available from Bruker Spatial Biology (https://brukerspatialbiology.com/products/cosmx-spatial-molecular-imager/ffpe-dataset/nsclc-ffpe-dataset/) ^46^. The serial CosMx sections of one lung tumor, with STIM alignment and annotations, are available from Zenodo (https://doi.org/10.5281/zenodo.7899173) ^47^. The gastric cancer Visium data are available upon request.

## Code availability

ComProg is available at GitHub (https://github.com/maiziezhoulab/ComProg).

---

**Extended Data Fig. 1.**
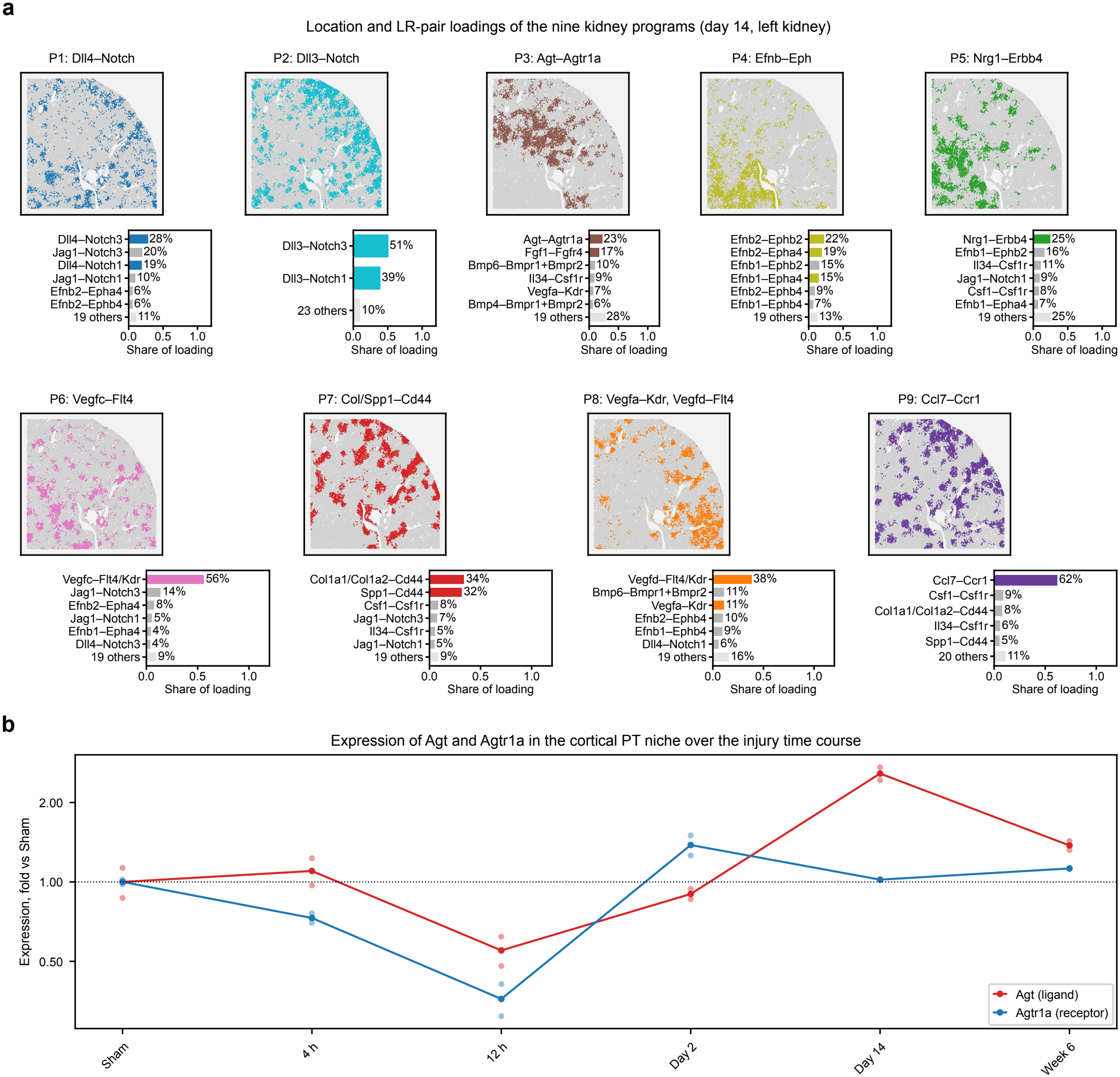
Communication programs in the mouse kidney. **(a)** Program-high cells (colored) of each of the nine kidney programs (P1–P9) in the day 14 left kidney, over all other cells (grey), and the share of the loading of each program contributed by each LR pair (bar plots). Core pairs are colored, and pairs with smaller shares are grouped as others. **(b)** Expression of *Agt* (ligand) and *Agtr1a* (receptor) in the cortical PT niche over the time course, as fold change relative to the mean of the two sham sections (log scale). Dotted line, no change. Points, left and right kidneys. Lines, means.

**Extended Data Fig. 2.**
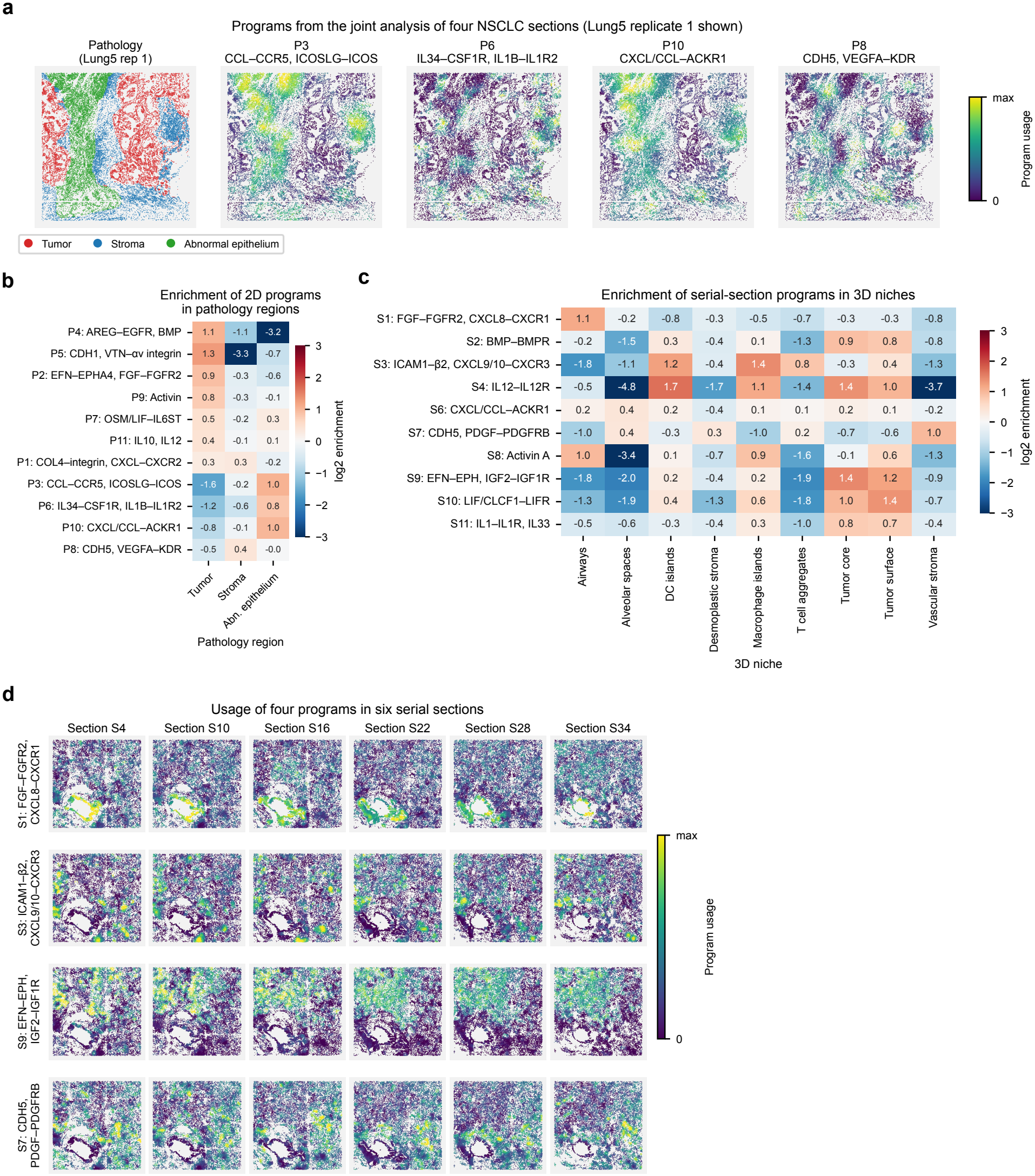
Communication programs in NSCLC sections and serial sections. Programs of the joint analysis in **a** and **b** are numbered separately from those in Fig. 4. **(a)** Pathology annotation and usage of four programs from the joint analysis of four NSCLC sections from two patients, shown for Lung5 replicate 1, P3 (CCL–CCR5, ICOSLG–ICOS), P6 (IL34–CSF1R, IL1B–IL1R2), P10 (CXCL/CCL–ACKR1) and P8 (CDH5, VEGFA–KDR). Color scales run from 0 to the 99th percentile of each program. **(b)** log_2_ enrichment of the jointly analyzed programs in the three pathology regions. **(c)** log_2_ enrichment of the serial-section programs in the 3D niches of the original study. S5 is not shown (Methods). **(d)** Usage of S1, S3, S9 and S7 in the six serial sections, with a color scale from 0 to the 99th percentile over all sections.

**Extended Data Fig. 3.**
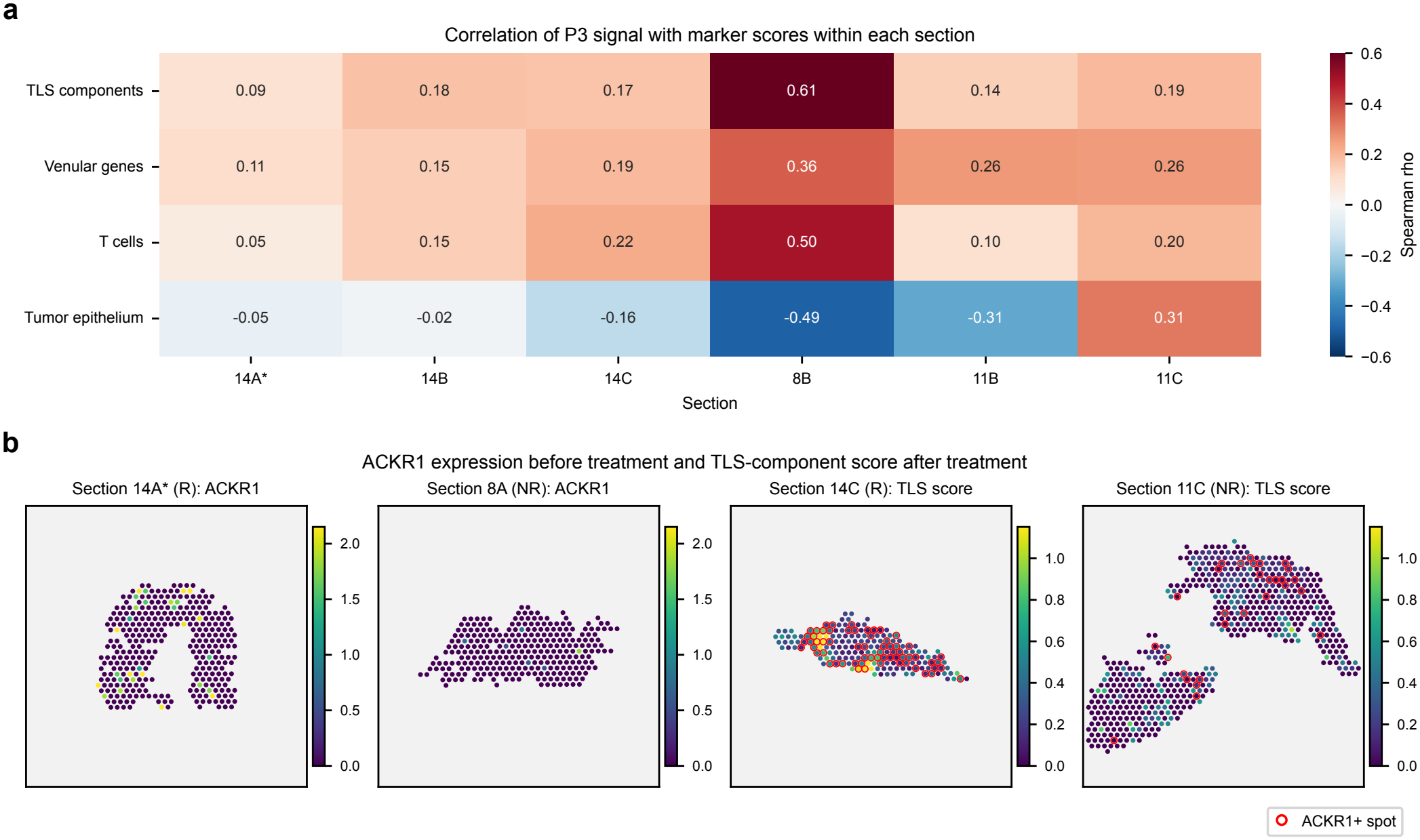
The chemokine–ACKR1 program, venules and TLS components in gastric cancer. **(a)** Spearman correlation across spots, within each of the six sections in which P3 was detected, between the signal of P3 and scores of TLS components (*CXCL13, MS4A1, CR2* and *LTB*), venular genes (*CHST4, MADCAM1* and *SELE*), T cells (*CD3E, CD8A* and *GZMK*) and tumor epithelium (*EPCAM* and *KRT8*). Asterisk, shallow section. **(b)** Log-normalized *ACKR1* expression before treatment in the responder (14A) and a non-responder (8A), and TLS-component score after treatment in the responder (14C) and a non-responder (11C). Red circles, *ACKR1*^+^ spots. R, responder. NR, non-responder.

